# From plants to landscapes: a daily-resolution framework for modelling floral resource dynamics under land-use and climate change

**DOI:** 10.64898/2026.12.18.775263

**Authors:** Elżbieta Ziółkowska, Jacek Jachuła, Zuzanna M. Filipiak, Aleksandra Walczyńska, Grzegorz Sowa, Łukasz Mikołajczyk, Michał Filipiak

## Abstract

Nectar and pollen are dynamically fluctuating ecological resources that fuel food webs, sustain pollinators, and support agricultural productivity and food security. However, global change is increasingly decoupling their supply from consumer demand by disrupting the timing and spatial distribution of floral resources. Although existing approaches quantify individual components of this problem, such as species-level floral traits or total nectar supply under static landscape conditions, none integrate phenology-driven dynamic daily production with explicit scaling from plant individuals to habitats and whole landscapes.

Addressing the aforementioned gap, we present the Floral Resource Calculator: a modular, open-source framework combining plant resource production, flowering abundance, phenology, and landscape composition to estimate daily nectar, sugar, and pollen supply, from individual plants up to entire landscapes. Standardised, openly available “living” databases covering over 400 European plant species underpin the framework, allowing species-level models to be aggregated hierarchically into plant communities, habitats, and landscapes without losing daily resolution. Two case studies demonstrate how the framework reveals changes in resources that annual or single-resource assessments overlook − Example 1: Successional change within a habitat: land abandonment and biological invasion, and Example 2: Landscape-scale management scenarios: intensification, diversification, and the agri-environment policy context.

By mapping floral resources in terms of space, time and taxonomic composition, the framework provides a reproducible tool for testing global-change-related hypotheses, comparing management scenarios and providing realistic resource data for pollinator and ecosystem models. Thanks to its modular design, the framework can be continuously improved as phenological and floral-trait data expand.

## Introduction

Nectar and pollen underpin the functioning of ecosystems, fuelling food webs and supporting decomposition, nutrient cycling, and productivity (Shumilovskikh et al. 2015; Liénart et al. 2022). Nectar and pollen consumers are diverse; they include pollinators, litter decomposers, and carnivores, and range from insects, crustaceans and spiders to amphibians, birds and mammals (Smith & Mommsen 1984; Willmer 2011; Eggs & Sanders 2013; Filipiak 2016; Kloh et al. 2023, 2024). The socio-economic significance of these consumers extends to crop pollination, honey production, and food security (Klein et al. 2007; Garibaldi et al. 2022). While nectar provides energy essential for adult consumers, pollen is a protein-rich food of high nutritional quality, vital for juvenile development (Willmer 2011; Filipiak et al. 2023), making simultaneous assessment of both resources ecologically essential. Existing data, however, are typically reported only annually, obscuring the seasonal pulses that drive resource availability. These pulses are set by species-specific flowering phenologies, increasingly destabilised under climate change, land-use modification, and habitat loss (Kharouba et al. 2018; Slominski & Burkle 2021), with cascading consequences for biodiversity, ecological interactions, and trophic networks (Potts et al. 2010; Gérard et al. 2020).

Detecting and predicting these consequences requires data and tools built at the resolution at which they actually occur: species-by-species, day-by-day, across real landscapes. Although existing approaches address some aspects of this problem, they do not cover the entire chain. Species-level trait databases compile nectar, pollen, and sugar production for hundreds to over a thousand of European plants (Baude et al. 2016, 2025; Filipiak et al. 2022; Baden-Böhm et al. 2022; Walczyńska et al. 2025). However, floral resource data often arrive in incompatible units across sources, and harmonising them is non-trivial; a complete standardised trait set remains achievable for only a subset of species, even after extensive curation. Local and habitat-scale studies have computed daily resource production from field-surveyed plant communities (e.g. Jachuła et al. 2021, 2022), yielding ecologically detailed but site- and season-specific estimates not transferable to new landscapes without further fieldwork. Flowering phenology models covering broad sets of temperate plant species have also been developed, with some predicting mean or onset flowering dates for thousands of species (e.g. Park et al. 2019). However, these consistently stop short of modelling the full flowering window, and none connects predicted phenological timing to resource production quantities. National-scale assessments combining species productivity data with vegetation surveys can reveal landscape-level resource patterns (Baude et al. 2016), but remain restricted to nectar, operate monthly rather than daily, and depend on national survey infrastructure not available elsewhere. The present framework is built directly on all three streams: it draws on Filipiak et al. (2022) as its primary trait source, adopts the production equation of Jachuła et al. (2021) as its core computational step, and generalises the landscape-scaling logic of Baude et al. (2016). It addresses their collective limitations through standardised unit harmonisation across 417 plant entries and temperature-driven phenology models parameterised from ∼7 million European records. It uses explicit scaling to move from individual plants through plant communities and habitats to entire landscapes, whether existing in reality or designed to test management scenarios. It also represents within-season resource dynamics more realistically than earlier approaches, tracking not only how much is produced but also when it is produced (see Methods).

By enabling temporally explicit upscaling of floral resource availability across space and time, this framework opens new opportunities to test ecological hypotheses, evaluate land-use scenarios, and quantify how phenological change propagates through food webs. We demonstrate these capabilities through two case studies: tracking resource change across successional habitat abandonment and evaluating landscape management scenarios in a real agricultural landscape, before discussing applications, assumptions, and future directions.

Table 1 outlines example research questions the framework is positioned to address: a critical step towards mechanistic understanding of the links between plant phenology, resource availability, and trophic interactions in a rapidly changing world.

**Table 1.** Examples of important unsolved research challenges in various areas of life sciences that can be addressed using the described method.

| **Research areas** | **Examples of research questions** | **The possible scientific and applied outcomes** |
|---|---|---|
| Energy flow and nutrient cycling<br>Ecosystem ecology, trophic interactions, food web ecology | How much energy and matter enter food webs via nectar and pollen, and how does the timing and magnitude of these pulses vary across taxa, ecosystems, and biomes?<br>Does altering the spatial and temporal dynamics of floral resources destabilise energy and matter flow through food webs? | Understanding how energy and nutrient fluxes through food webs respond to changes in plant community composition and climate-driven phenological shifts<br>Predicting future changes in the amount and timing of nutrients entering food webs under global change |
| Plant-pollinator interactions<br>Conservation and management of wild and managed pollinators<br>Conservation biology, agricultural sciences | How do land-use and climate-driven phenological shifts affect floral resource availability for wild and managed pollinators, and how can negative effects be mitigated?<br>Which plant species should be introduced or enhanced at a given location to close resource gaps caused by phenological change, land-use change, or biological invasion? | Scenario-based forecasting of how floral resource availability, and its downstream effects on pollinator management and food-web functioning, will change under global change<br>A practical tool for identifying which plant species to introduce at a given location to optimise the pollinator food base |

## Methods

### Modelling Framework and Tool Capabilities

The framework is implemented as an open-source Python tool, the Floral Resource Calculator, delivered as an interactive Jupyter/Voilà web application (Kluyver et al. 2016; see Data Availability Statement for access and deployment options). The framework is designed to serve two complementary purposes: as a standalone tool for direct assessment of floral resource availability, landscape comparison, and land-use scenario testing, without requiring any additional simulation environment, and as a floral resource input layer for agent-based and other spatially explicit population models that require the exact timing and spatial distribution of daily, species-resolved resource estimates. The framework has already been incorporated into the ALMaSS landscape simulation system (Topping & Duan 2024) and applied within the ApisRAM honeybee model (Capela et al. 2024) and model of *Osmia bicornis* (Ziółkowska et al. 2023), providing independent operational validation of the framework’s outputs beyond the case studies presented here.

The framework has three hierarchical levels (Figure 1). At the species level, the user selects a plant species from a predefined list, and the tool generates a species-specific model of daily pollen, nectar, and sugar production per unit area across the year, based on floral unit production, flowering abundance, and phenology (Equation 1). At the habitat level, species-level models are aggregated according to the species composition of a plant community, either selected from a predefined list of semi-natural and man-made, non-cropped habitats or supplied by the user as a custom community composition file. The composition of a predefined habitat can also be edited directly in the application: species can be added or removed, and their cover changed. The result is stored as a separate, modified habitat, and the original remains unchanged. This allows composition scenarios to be tested and compared with the original community, for example sowing or enhancing selected species to close a seasonal resource gap, or an invasive species replacing native ones. At the landscape level, habitat-level outputs are further upscaled using either a land use/land cover raster with a linked habitat-code description file, or a precomputed table of each habitat’s area share within the landscape.

**Figure 1.**
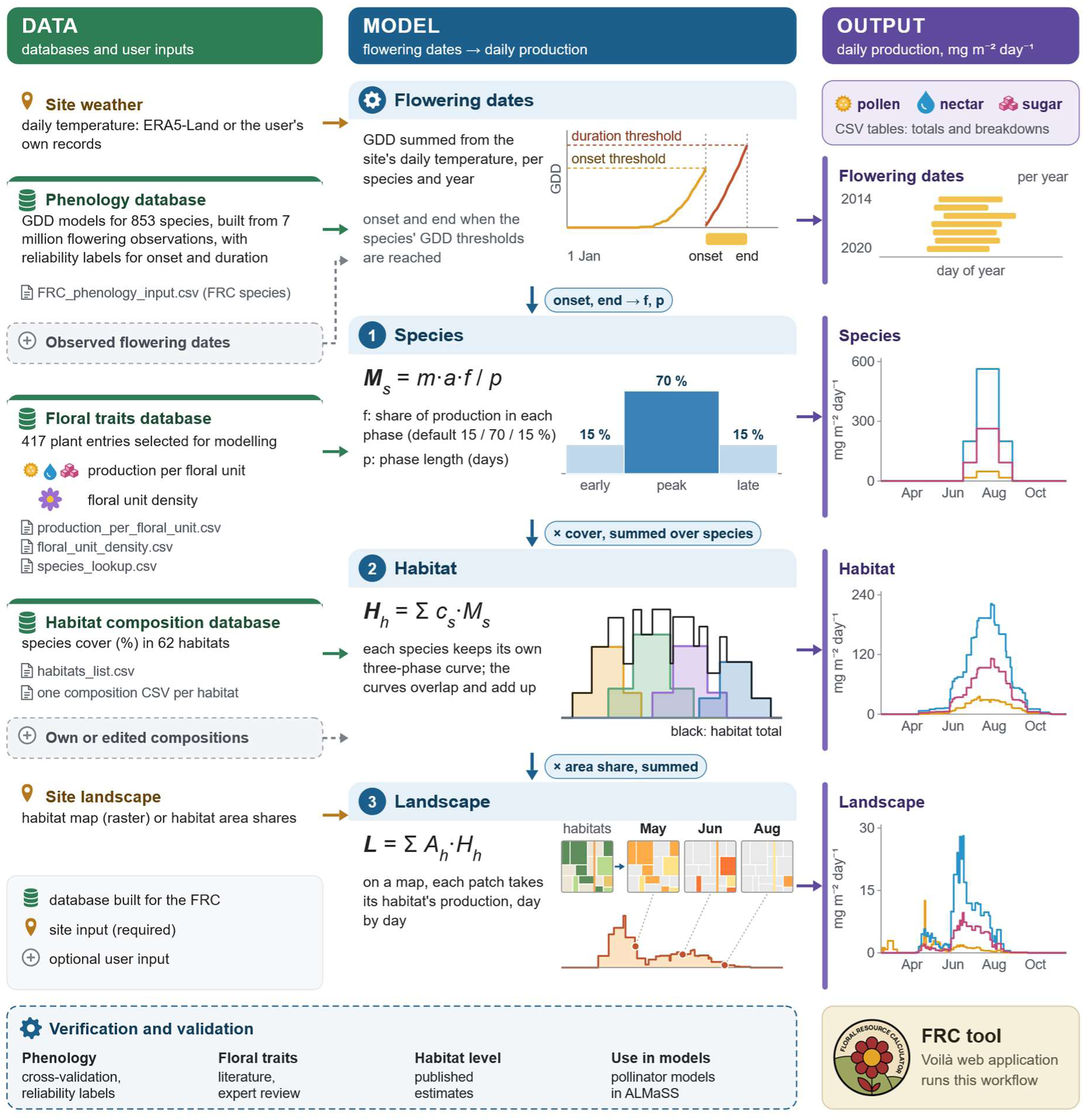
Modelling workflow of the Floral Resource Calculator (FRC), from input data through flowering dates and species, habitat and landscape levels to daily pollen, nectar and sugar production. Model-column graphs are schematic; landscape maps show daily production in May, June and August (grey, none). Output values decrease from species to landscape because species production is calculated at full cover, habitat production is weighted by species cover, and landscape production by habitat area share, which includes non-flowering land such as arable fields. An overview of the FRC tool, a Voilà web application implementing this workflow, is given in Supplementary Materials S4, Figure S4.1.

The daily resource production for each species is computed using Equation 1 (Jachuła et al. 2021):

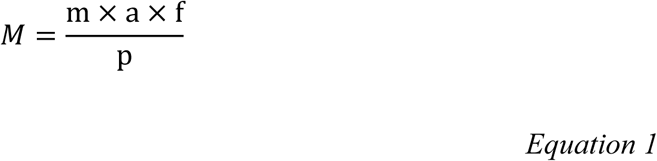

where *M* is the mass of resources available per day (mg/m^2^/day); *m* is the resource production per floral unit (mg); *a* is floral abundance (floral units/m^2^), measured for a uniform area occupied by a single species; *f* is the flowering phase factor; and *p* is the duration of the flowering phase (days). Following Jachuła et al. (2021), *f* allocates, by default, 70% of total nectar, sugar and pollen production to the peak (full-bloom) phase and 15% to each of the early and late phases (beginning and end of flowering) (Supplementary Materials S4, Figure S4.2); these default shares are user-adjustable within the tool. Where the full-bloom phase falls within the flowering window is set independently of these shares: by default it spans the middle 45% of the flowering period (the mean across Jachuła et al. (2021, 2022) field observations), but this boundary can be overridden per species wherever better phenological data exist. Phase timing is otherwise determined by flowering phenology models (see Flowering Phenology, below) or supplied by the user, using temperature data that is either user-uploaded or fetched via a public API (Open-Meteo) from the global ERA5-Land reanalysis (Muñoz-Sabater et al. 2021), extending coverage beyond Europe.

Daily production is calculated per species and compiled into data frames describing seasonal pollen, nectar, and sugar distribution per m^2^. At the species level, these serve directly as outputs; at the habitat level, species-level estimates are weighted by each species’ coverage percentage within the plant community and summed across all species to produce community-level daily totals; at the landscape level, habitat-level totals are further weighted by habitat area coverage within the landscape raster to produce spatially explicit landscape estimates. Outputs are both tabular and graphical, depending on analysis level (see Output Data, below).

### Input And Output Data Structure

#### Input Data

Three inputs generate a species-level model: (1) resource production per floral unit (pollen, nectar, sugar; µg), (2) flowering abundance (floral units/m², assuming full coverage and uniform distribution), and (3) flowering phenology (GDD-based onset and duration thresholds, fitted per species; see Flowering Phenology, below). These are provided as separate CSV files linked by the identifier PlantNo, listed in species_lookup.csv (Figure 1). Running a phenology-driven simulation additionally requires temperature data for the target location and period, either fetched automatically via a public API (Open-Meteo, ERA5-Land reanalysis) or supplied by the user as a CSV. Species-level phenology can alternatively be provided directly by the user as a CSV, bypassing the GDD-based modelling entirely.

Habitat-level models require a separate CSV per habitat specifying each plant species and its average percentage cover, with all built-in and user-added habitats registered in *habitats_list.csv*. Landscape-level models additionally require either a land use/land cover raster (GeoTIFF, IMG, or ASCII grid, read via rasterio) and a linked description file mapping raster values to habitat codes, or, without a raster, a precomputed table of each habitat’s area share within the landscape; the description file and precomputed table are both plain-text CSV. Every habitat referenced, whether via the raster or the area-share table, must have a corresponding plant community defined, either selected from the tool’s pre-built library or added by the user before modelling proceeds. Required formats and input data structure are described in the README file.

#### Output data

The tool produces three core tables (pollen, nectar, sugar) reporting daily production at the species level; at the habitat and landscape levels, this expands to six tables (pollen, nectar, and sugar, each reported both as a combined total and broken down by contributing species), alongside a suite of visualisation types, including daily-distribution, relative-contribution, pie, habitat-comparison, and flowering-date trend plots, plus an interactive spatial animation at the landscape level, all summarised in Supplementary Materials S4, Table S4.1.

### Data Sourcing, Processing and Reliability Assessment

#### Floral Resource Production and Flowering Abundance

Production and abundance data are incomplete for many species, so species were selected to maximise coverage of major flowering plants across biogeographical regions (Supplementary Materials S1). The core dataset, Filipiak et al. (2022), compiled records up to 2020; species missing from this source, particularly ecologically important trees, were supplemented through targeted literature searches. The resulting values were then reviewed by a domain expert (J. Jachuła), and each was confirmed or corrected using the literature, the expert’s own measurements (unpublished data) or recalculation. Every correction is labelled by source and documented in the Supplementary Data. Mean values were used for modelling; minimum, maximum and number of entries are retained but refer to the original database records only. Production values are species-level wherever possible. Genus-level values were accepted only where species-level data were unavailable and the expert agreed. Family-level values were not used and are coded as no data. Flowering abundance was also retained at species level, with genus-level values accepted only in rare cases on expert advice. For trees, floral units per plant were combined with plant density or crown projection to derive per-area abundance (Supplementary Materials S2).

#### Flowering Phenology

By default, phenology is modelled per species using the Spring-Warming growing degree-day (GDD) approach (Hunter & Lechowicz 1992), fitted separately for flowering onset and for flowering duration (accumulated from the predicted onset day), with base temperatures selected by cross-validation, against a compiled database of ∼7 million European flowering observations (Supplementary Materials S3, Table S3.1). This model was chosen for its simplicity, low data requirements, and established performance across temperate regions (Rauschkolb et al. 2025). Critically, the framework models both flowering onset and end rather than onset alone, enabling the full within-season resource production curve to be computed; this distinguishes the approach from most multi-species phenological tools, which predict only when flowering begins. Each species’ fitted parameters, stored in *FRC_phenology_input.csv*, carry a per-stage reliability label surfaced to users alongside every prediction (Supplementary Materials S3, Table S3.5).

### Current state of the input databases and the tool

The framework currently spans 417 plant entries (415 distinct species; two species, Cerastium fontanum and Salix cinerea, are each listed at two infraspecific levels). Pollen data are available for 336 entries, nectar and sugar for 385, and complete resource information (all three) for 331; flowering abundance data are available for 293 entries, including 23 trees and shrubs whose per-tree counts or other non-area bases were converted to per-area estimates (Supplementary Materials S2.2). A phenology observation database underpins GDD-based phenology models for 276 of the 417 entries. Of these, 200 species have complete information across all required data types and can currently be simulated.

Plant compositions are defined for 62 habitats: 46 semi-natural habitats based on BIOEUNIS (Alves da Silva et al. 2021, 2022) spanning the Atlantic, Boreal, and Continental biogeographical regions, and 16 man-made, non-cropped habitats (e.g. woodlots, road verges, fallow land), defined following Jachuła et al. (2021).

### Case Study Presenting ‘Floral Resource Calculator’ Capabilities

Two of the most consequential global change processes affecting pollinator food webs are land-use intensification and agricultural land abandonment, both of which alter the quantity, seasonal distribution, and species composition of floral resources in ways invisible to annual or habitat-aggregate assessments but quantifiable with daily, species-resolved modelling (Potts et al. 2010; Gérard et al. 2020). We demonstrate the framework’s capacity to quantify these consequences at the scales where management decisions are made, namely the habitat and the landscape, using examples directly relevant to European agricultural systems and the policy instruments designed to manage them.

### Example 1: Successional change within a habitat: land abandonment and biological invasion

Agricultural land abandonment is increasing across Europe, with consequences for floral resource availability that depend on successional stage and dominant species, requiring daily, species-resolved modelling to reveal. We modelled pollen, nectar, and sugar production across four fallow abandonment stages (1–2 to 11–15 years), tracking quantity, timing, and species composition (Figure 2; Supplementary Materials S5.2, Table S5.1). Peak daily production of nectar and sugar was highest at the 6–10 years stage, despite far lower species diversity there, whereas peak daily pollen production was highest at 11–15 years, driven by *Artemisia vulgaris*. Seasonal totals were highest earlier in succession: pollen at 3–5 years, nectar at 1–2 years and sugar at 3–5 years (nectar and sugar differed by less than 2% between these two stages). By the 6–10 years stage, all three resources had collapsed toward near-monoculture dominance by two invasive goldenrods, *Solidago canadensis* and *S. gigantea* (together 77–97% of seasonal production), reducing a diverse, multi-peaked curve to a single late-season pulse. Recovery at 11–15 years was partial and resource-dependent: pollen regained co-contributing species (*A. vulgaris*, *Hypericum perforatum*, *Cirsium arvense*), while nectar and sugar remained dominated by *S. canadensis* and *Achillea millefolium* (together 85–87%). Leading species also differed by resource at the earliest stage: *Raphanus raphanistrum* for pollen*, Stachys palustris* for nectar and sugar. This species-level decoupling, invisible to single-resource approaches, is directly relevant to specialist and generalist pollinators’ foraging needs, and illustrates how biological invasion can restructure floral resource supply in ways aggregate abundance metrics miss entirely.

**Figure 2.**
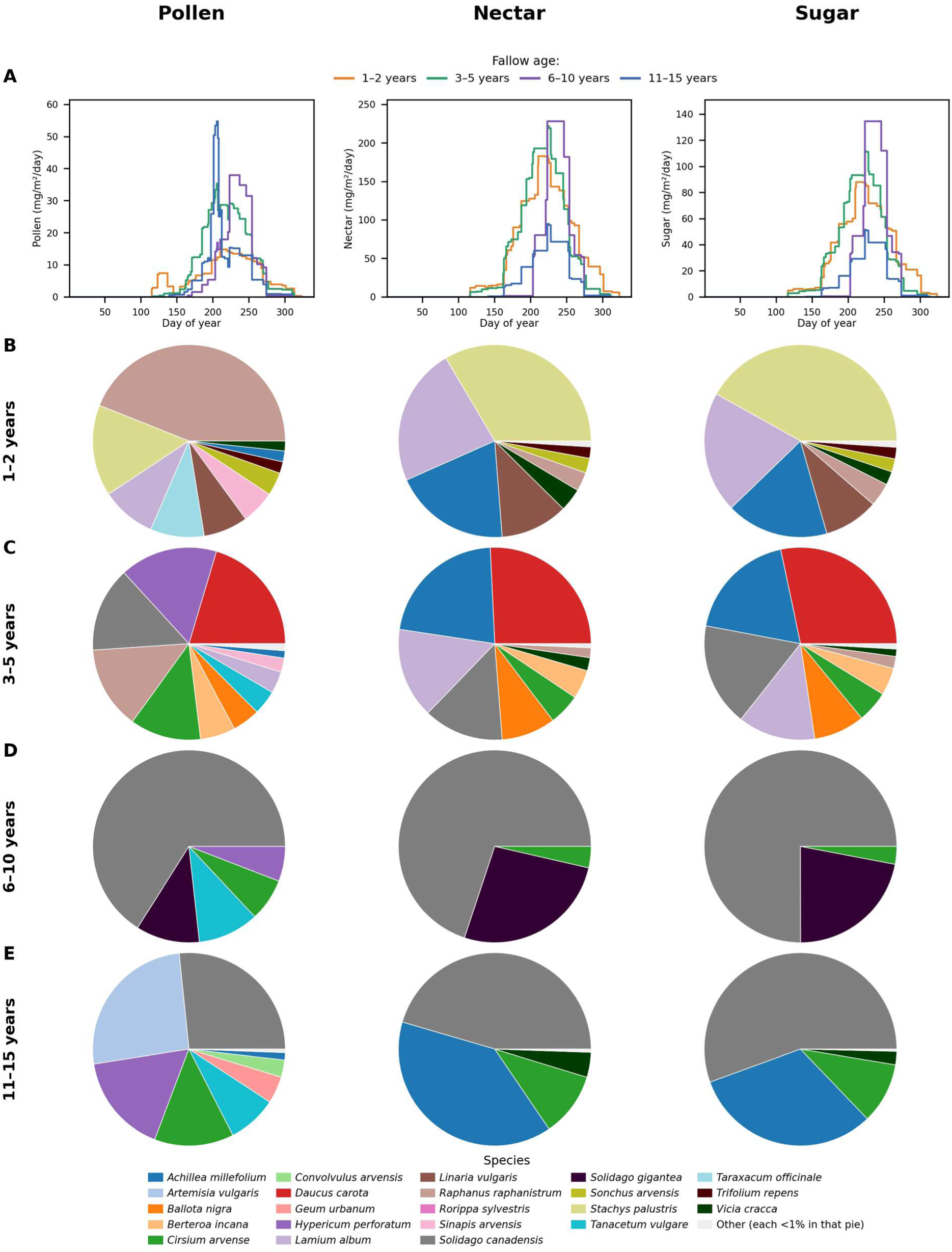
Floral resource production across a fallow successional chronosequence (1–2, 3–5, 6–10, and 11–15 years since abandonment), for pollen, nectar, and sugar. Habitat composition (species and their cover) is taken from Jachuła et al. (2021, 2022). (A) Daily production summed across all species present at each fallow age, representative year 2015. (B–E) Species contribution to total seasonal production at each fallow age (rows), for each resource (columns); one row per successional stage. Species colors are consistent across all panels and resources (legend below); species contributing less than 1% of a given pie’s total are grouped into “Other.”

### Example 2: Landscape-scale management scenarios: intensification, diversification, and the agri-environment policy context

Agricultural intensification is the primary driver of pollinator decline globally, and European agri-environment policy is actively seeking evidence on which landscape management interventions most effectively restore floral resource provision. We applied the framework to a 1 × 1 km agricultural landscape (1 m² resolution) in central Poland to demonstrate landscape-level scenario evaluation under four management interventions directly relevant to this policy context (Figure 3; results for nectar, and 20-year interannual robustness checks, in Supplementary Materials S5.3). In the baseline scenario (scenario 0), peak daily pollen production reached ∼12.5 kg/km²/day (a single day of *Fraxinus excelsior* flowering), with continental woodland and wet grasslands jointly supplying 89% of seasonal output. Converting 10% of arable land to early-successional fallow (scenario 1) raised seasonal pollen production by 50%, with fallow forbs becoming the second-largest contributor (33% of the total). Adding field margins (scenario 2) produced a smaller but still substantial gain (+46%), and combining both interventions (scenario 3) nearly doubled seasonal production (+89%), confirming largely additive rather than redundant gains. Pasture intensification (scenario 4) reduced seasonal pollen production by 21% as wet grasslands, which had supplied most of the mid-summer output, were removed entirely. However, total floral resource production season length was unaffected as minor sources persisted. This collapse in mid-season reliability is not reflected in the aggregate seasonal total alone (mean pollen production on days 160–240 fell by 53%). This resource-type asymmetry was far more pronounced for nectar than for pollen: the same pasture-intensification loss reached 51% of seasonal nectar output, and fallow’s advantage over field margins for this energetic reward (+99% vs. +26%) far exceeded its more modest edge for pollen (+50% vs. +46%). Because pollen and nectar serve different pollinator needs, a pollen-only assessment would underestimate both the cost of losing wet grassland and the comparative value of fallow land for providing energy. These results demonstrate how the framework distinguishes between the quantitative and compositional consequences of land-use change, and how these consequences can diverge across resource types (nectar and pollen) that different pollinator life stages and taxa depend on.

**Figure 3.**
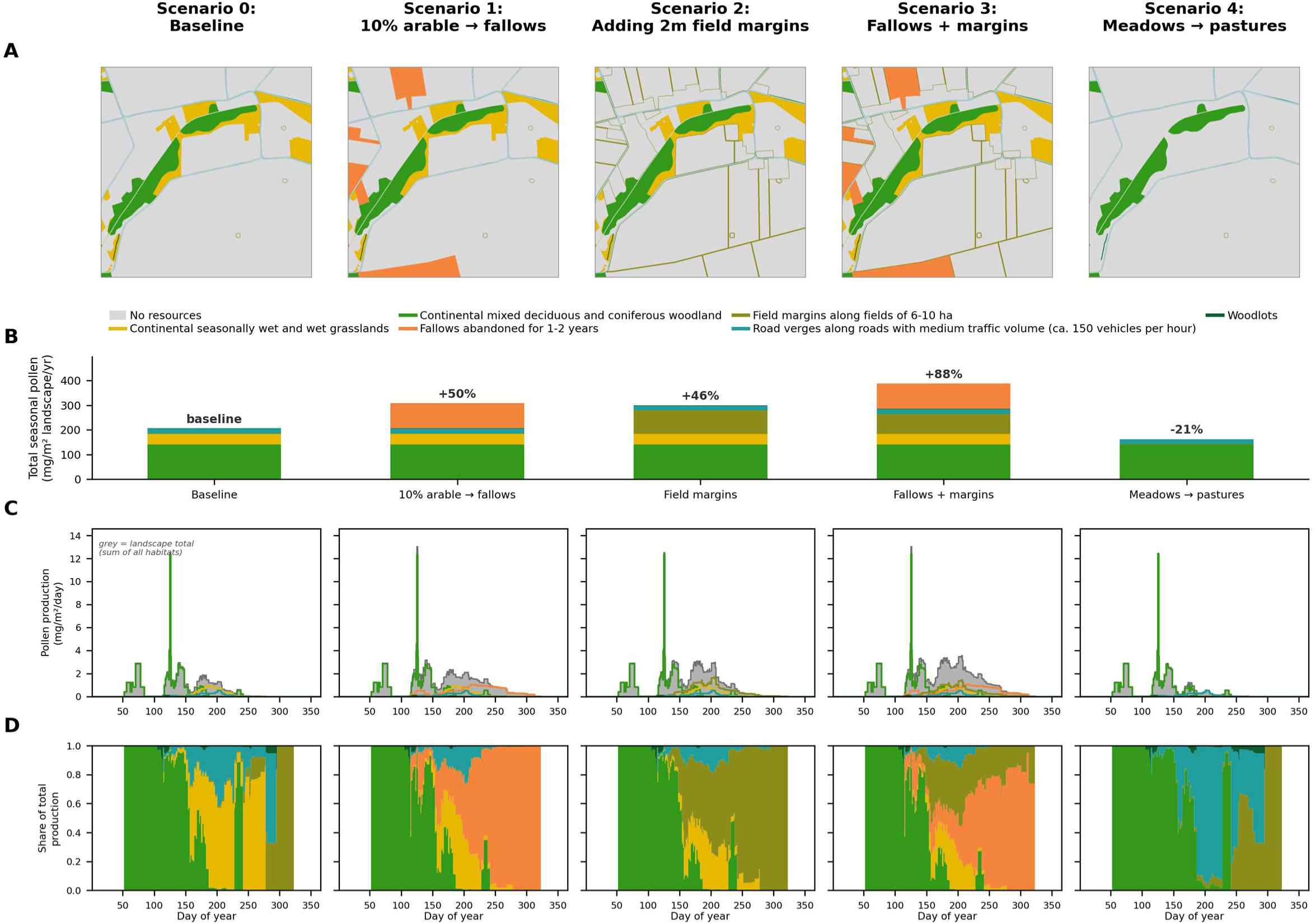
Floral resource production across five landscape-management scenarios in a 1 × 1 km agricultural landscape in central Poland. (A) Landscape composition maps. (B) Total seasonal pollen production by habitat, with percentage change relative to baseline (scenario 0) labeled above each bar. (C) Daily pollen production by habitat and landscape total (grey; representative year 2015). (D) Relative habitat contribution to daily pollen production across the season. Figure S5.1 in the Supplementary materials S5 presents results for nectar production. Scenarios: scenario 0 − baseline landscape; scenario 1 − 10% of arable land converted to early-successional fallow (1–2 years post-abandonment); scenario 2 − addition of 2 m field margins along arable field boundaries; scenario 3 − combined scenario 1 + scenario 2; scenario 4 − conversion of semi-natural wet grasslands (Continental seasonally wet and wet grasslands, CON_E3) to intensively managed pasture (no floral resources). Colors are consistent across panels A–D; grey in panel C denotes the landscape total (sum of all habitats), distinct from the light grey “no resources” land cover shown in panel A.

### Potential applications

Beyond these examples, the framework supports assessing baseline floral resource availability for nature conservation planning purposes, as well as to forecast the combined effects of climate-driven phenological shifts and land-use changes on floral resources in a given landscape. Its spatially explicit, daily-resolution outputs can also be fed directly into ecosystem-service tools, such as InVEST Pollination (Lonsdorf et al. 2009). This provides species- and habitat-specific resource dynamics, which static land-cover suitability scores cannot offer.

## Discussion

### Strengths and contributions of the framework

Two methodological advances allow the framework to resolve daily dynamics across organisational scales. First, it distributes production across the early, peak, and late flowering phases using a step function (which can be directly based on field observations), rather than the triangular curve used in earlier assessments (Baude et al. 2016), giving a more accurate description of how resources are actually distributed across the flowering period. Second, it couples this production function with temperature-driven models of flowering onset and end. Together, these advances allow both the magnitude and timing of floral resources to respond to changing climate and plant-community composition.

As introduced above, the framework builds directly on and extends three previously separate methodological approaches (Jachuła et al. 2021; Filipiak et al. 2022; Baude et al. 2016). It is also designed to be modified and expanded rather than fixed. Its “living databases” can be updated as new data become available, and users can substitute their own plant community compositions (or modify the predefined ones in the application to test scenarios), temperature records, or phenology models, for example replacing the current Growing Degree Day approach with more advanced alternatives. That this flexibility translates into practical reuse is demonstrated by the existing integration of the framework into ALMaSS (described in Methods); these applications also serve as independent operational validation of the framework outputs, confirming that the daily resource estimates it produces are of sufficient quality and format to serve as trusted inputs to peer-reviewed population-level research.

### Assumptions and simplifications

As with any modelling approach, the framework necessarily simplifies processes that vary in nature. Annual production per floral unit is held constant, with only its temporal distribution responding to temperature; although production is known to also vary with precipitation, humidity, and pollinator visitation (Petanidou & Smets 1996; Willmer 2011), fixing this term ensures robust predictions even where multi-year datasets are unavailable.

Flowering abundance is assumed to reflect conditions where a species fully occupies its unit area, allowing abundance to be scaled to community and habitat level using plant cover; because source data did not always clearly specify the cover conditions under which abundance was measured, this assumption may lead to underestimation for non-uniform or patchy stands, a limitation inherited from the underlying literature rather than introduced by the framework itself. For trees and shrubs, abundance is based on counts from few trees and is applied at full crown cover, so values for insect-pollinated species may be overestimated (Supplementary Materials S6). Similarly, the proportion of resources allocated to the flowering peak versus the surrounding phases is user-adjustable but applied uniformly across species by default, reflecting limited species-specific evidence on how this proportion varies. Where the peak falls within the flowering window is a separate, species-specific parameter, defaulting to the mean timing observed by Jachuła et al. (2021) but substitutable per species as better data become available.

Phenology models were fitted against a compiled database of ∼7 million European flowering observations using ERA5-Land temperature data, accessed via a fast, no-upload API (Open-Meteo) (see Flowering Phenology). Because ERA5-Land’s temperature record is global, the tool can generate predictions anywhere; however, since the calibration data are Europe-only, predictions for locations further from this coverage extrapolate beyond the models’ calibration domain, with uncertainty that grows accordingly. This is flagged to users at the point of location selection.

### Validation and accuracy assessment

Full empirical validation at the habitat level is constrained by the availability of plant composition data for real habitats; we therefore validated the framework component by component rather than as a single integrated output. Phenology models were evaluated by leave-one-out cross-validation against both RMSE and MAE, with the outcome reflected in a per-stage reliability label reported for every species (Supplementary Materials S3.2); floral unit production and abundance values were checked against Filipiak et al. (2022) and reviewed by domain experts, with additional literature searches conducted wherever values were uncertain, particularly for ecologically important tree species. At the habitat level, predictions for man-made, non-cropped habitats were compared against published empirical estimates (Jachuła et al. 2021, 2022) and showed good consistency, supporting the reliability of the framework’s outputs.

### Current coverage and future directions

The database holds production data for 417 plant entries (415 distinct species); 331 of them (329 species) have complete production data for all three floral resources (pollen, nectar and sugar). A species can be simulated in the FRC tool if floral unit abundance, production data for pollen (or for nectar and sugar together) and a usable phenology model are available; this applies to 200 species. Habitat compositions are defined for 62 predefined habitat types. The share of a habitat’s vegetation cover that is represented by species that can be simulated differs among habitats; for each habitat, the tool reports which species are excluded and why, so that the represented share can be judged. The principal gaps are in flowering abundance data, particularly for trees, and in phenology end dates, which are less consistently reported than onset dates (Templ et al. 2018); production data are largely complete. These limitations affect species breadth rather than operational reliability for the habitats and landscapes the framework currently supports, and they are actively narrowing: a targeted review of grey and non-English literature has already substantially enriched the trait databases (Walczyńska et al. 2025), and the Better-B Horizon Europe project (https://www.better-b.eu/) is developing hybrid phenology models that incorporate additional parameters like day length, winter chilling, and rainfall. Because the databases are versioned, openly maintained, and structured to accept new data without altering the computational core, every improvement in species coverage translates directly into improved landscape-level predictions.

Looking further ahead, as data on the chemical composition of nectar and pollen accumulate across species, it will become possible to extend the framework from modelling resource quantity to modelling resource quality, converting daily resource mass into the mass and proportions of nutrients composing floral resources and relevant to pollinator nutritional ecology (Filipiak & Filipiak 2022; Filipiak et al. 2023), nutrient cycling, biogeochemical processes and ecosystem ecology (Filipiak 2016; Filipiak & Filipiak 2022). The framework is therefore not a finished product but a growing infrastructure designed to become more precise as data improve, and already sufficiently complete to address the questions motivating its development. Together, the case studies presented here, the validation against published habitat-level estimates, and the active integration of the framework into peer-reviewed pollinator population models demonstrate that daily, species-resolved, landscape-scale modelling of floral resource is not only feasible, but also operational. The Floral Resource Calculator is a tool that can be used to quantify the impact of global change on the floral resource base that underpins the functioning of individual organisms, their populations and communities, and drives ecological interactions, food webs and ecosystems.

## Author Contributions

**Elżbieta Ziółkowska**: conceptualization (equal), data curation (supporting), formal analysis (lead), investigation (lead), methodology (lead), software (lead), supervision, validation (equal), visualization (lead), writing – original draft preparation (equal)

**Jacek Jachuła**: data curation (supporting), investigation (supporting), methodology (supporting), validation (equal), writing – review & editing (equal)

**Zuzanna Filipiak**: data curation (lead), validation (equal), writing – review & editing (equal)

**Aleksandra Walczyńska**: investigation (supporting), methodology (supporting), validation (equal), writing – review & editing (equal)

**Grzegorz Sowa:** software (supporting), validation (equal), writing – review & editing (equal)

**Łukasz Mikołajczyk:** software (supporting), validation (equal), writing – review & editing (equal)

**Michał Filipiak**: conceptualization (equal), methodology (supporting), validation (equal), writing – original draft preparation (equal)

## Data Availability Statement

The Floral Resource Calculator and its input databases (v1.1.0, 17.12.2026) are available via GitHub (https://github.com/elaziolkowska/Floral_resource_calculator), including a README file and a full user manual, and are permanently archived on Zenodo (https://doi.org/10.5281/zenodo.25330603). The tool’s code is released under the MIT licence; species-level phenology, production, and abundance parameters are derived from various resources and should be cited accordingly if reused independently of the tool, and weather data fetched via Open-Meteo (ERA5-Land) are licensed CC BY 4.0 by Open-Meteo and are not redistributed here. Databases will be updated under semantic versioning as new data become available; users should cite both the tool (via its Zenodo DOI) and this manuscript, and acknowledge primary data sources where applicable.

## Acknowledgements

This work was supported by the Better-B project, which has received funding from the European Union, the Swiss State Secretariat for Education, Research and Innovation (SERI) and UK Research and Innovation (UKRI) under the UK government’s Horizon Europe funding guarantee (grant number 10068544), and by the Jagiellonian University in Kraków (Institute of Environmental Sciences, Faculty of Biology, N18/DBS/000022; N18/DBS/000024).

Use of AI tools: During preparation of this work the authors used Claude (Anthropic) for language editing, for support in designing the graphical abstract, Figure 1 and Supplementary Figure S4.1, and for assistance in checking the internal consistency of the databases and of the tool’s code and documentation. All content produced with this assistance was reviewed and edited by the authors, who take full responsibility for the accuracy of the manuscript, the Supplementary Materials, the data and the software.

