## Supplementary Materials for "From plants to landscapes: a daily-resolution framework for modelling floral resource dynamics under land-use and climate change"

**Correspondence author:**
Elżbieta Ziółkowska, e-mail: e.ziolkowska@uj.edu.pl, phone: (+48) 12 664 5143

Content

- S1. Selection of plants for modelling ... 3
- S2. Estimating floral resource production levels and flowering abundance ... 3
  - S2.1 Production of pollen, nectar and sugar ... 3
  - S2.2 Flowering abundance ... 4
  - S2.3 Species names and data files ... 8
- S3. Modelling of flowering phenology ... 8
  - S3.1 Flowering phenology observation database ... 9
  - S3.2 Growing degree-day modelling pipeline ... 12
    - S3.2.1 Modelling of flowering onset ... 13
    - S3.2.2 Flowering duration: *Tbase* / *Tupper* selection ... 15
    - S3.2.3 Outlier detection, fit quality, and bimodality ... 16
    - S3.2.4 Consolidation and reliability labelling ... 16
    - S3.2.5 Reliability classification reference ... 17
    - S3.2.6 Restricting results to the floral resource tool's species set ... 18
    - S3.2.7 Geographic extent and density of the calibration data ... 18
- S4. Tool functionality: outputs and analysis levels ... 20

### S1. Selection of plants for modelling

The initial selection of plant species for modelling aimed to include species that play a significant role as nectar and pollen producers. Selection was based on data from the “BIOEUNIS – Biogeographical EUNIS Level 2 Terrestrial Habitats: Database of Relevant Resources for Honey Bees”, developed within the B-GOOD project (Alves da Silva et al. 2021, 2022). This database provided information on the plant composition (average cover and percentage occurrence) of the main natural habitat types across Europe, defined according to the European Nature Information System (EUNIS) habitat classification at level 2 (https://eunis.eea.europa.eu/), separately for the biogeographical regions of Europe defined for the Habitats Directive (92/43/EEC) and the EMERALD Network under the Convention on the Conservation of European Wildlife and Natural Habitats (Bern Convention; Prod-ID: DAT-85-en, EEA 2016). Using this database allowed us to include both species whose individuals produce small quantities of floral resources but are abundant and cover extensive areas, and species whose individuals produce large quantities of floral resources but are less abundant and cover smaller areas. In this database, each plant within a given habitat type and biogeographical region was ranked by multiplying its average cover and percentage occurrence by a “bee-friendliness value”, a measure of its importance as a food source for honey bees (Alves da Silva et al. 2021); although primarily related to honey bees, this value also considered general pollination and pollen, nectar, and honey production. For modelling purposes, we used this ranking as a starting point, selecting plant species with at least low to moderate importance (an importance score of at least 20) within each EUNIS level-2 habitat of each biogeographical region of Europe.

Based on a literature review of nectar and pollen consumption by various organisms and on our own field observations, we then assessed how well this initial selection covered the floral resources used by pollinators and non-pollinating consumers, identifying gaps such as important wind-pollinated plants and insect-pollinated trees. These additional species were incorporated into the final list of plants for modelling.

### S2. Estimating floral resource production levels and flowering abundance

#### S2.1 Production of pollen, nectar and sugar

For each species selected for modelling, we extracted information on the minimum, maximum, and mean production of pollen, nectar, and sugar per floral unit (flower or inflorescence) from the literature records compiled by Filipiak et al. (2022), using all available records across sites, measurement years, and flora types. Because these records contained errors that we corrected (see below), the values used here differ in some cases from the original compilation. Before calculating these values, we applied the following pre-processing steps. Where resource production was reported per day of floral unit life, we recalculated it to production per floral unit using the species' mean flower longevity (days). Where a study reported nectar production without sugar production, or vice versa, we converted between the two using that study's own sugar concentration in nectar where available, or the mean sugar concentration otherwise; this ensured nectar and sugar values for a given species were always calculated from the same number of records, so that sugar values were always lower than nectar values. We reported minimum, maximum, and mean production values at the most detailed level of information available. Species-level data were preferred. Genus-level values were retained only where the expert (J. Jachuła) confirmed that they are representative of the species, given the morphological similarity of the floral units of congeners; these values are flagged by information level G. Family-level values were not used and were coded as no data. The taxa concerned and the underlying values are provided in Supplementary Data S1.

For species without production data in the records compiled by Filipiak et al. (2022), or with only genus- or family-level data, we conducted an additional targeted literature search, covering studies published after October 2020 (when the Filipiak et al. 2022 search was conducted) as well as older studies that were unpublished (e.g. conference proceedings, personal observations) or overlooked in the original compilation. New data collected this way for species with existing species-level records were incorporated into the production-value calculations.

We critically reviewed the final pollen, nectar, and sugar production values for reliability. Literature data sometimes contain errors, such as assigning the production of an entire inflorescence to a single flower, or a shifted decimal point; such errors are readily detected as outliers of one or more orders of magnitude, and including them would substantially bias maximum or minimum area-level production estimates. We removed such values and replaced them with the nearest reliable value. Genus-level estimates received particular scrutiny, including checks based on morphological similarity between the floral units of related species; where a species known from the literature not to produce nectar had a positive nectar value (typically an artefact of a wide genus-level range), we corrected this value to zero. Family-level estimates were excluded.

Each production value in Supplementary Data S1 carries a source label: "from database" (literature record taken unchanged from the compilation of Filipiak et al. 2022), "corrected" (replaced or complemented using literature, unpublished data or expert knowledge), "recalculated" (converted to the floral unit used by the tool, e.g. from production per day, or from florets to capitula, or calculated from stand-level production and abundance, as for *Pinus sylvestris* below), and "data excluded (family level)". The label "corrected" covers all three kinds of correction; the individual source of each correction is given in the reference columns of the production_supplementary sheet. The taxonomic level of each value (species, genus) is given as information level.

Pollen per inflorescence of *Pinus sylvestris* was calculated from stand-level production, because a value per inflorescence (183,820 µg; J. Jachuła, unpublished data) combined with the abundance of 369 inflorescences per $m^2$ (Section S2.2) gave about 680 kg/ha, far above the stand-level production reported for Scots pine. Mean annual pollen production in Finnish stands is about 9 kg/ha on a poor and about 35 kg/ha on a fertile site (Sarvas 1962, as cited in Chałupka & Rożkowski 2000). We used the value for the fertile site (3.5 g per $m^2$) and divided it by the abundance (368.58 inflorescences per $m^2$), which gave 9,495.9 µg per inflorescence.

#### S2.2 Flowering abundance

Flowering abundance is defined as the number of floral units (flowers or inflorescences) per $m^2$, assuming full coverage and uniform distribution. We extracted the minimum, maximum, and mean abundance from the same compilation, using only species-specific data summarised across sites, years, and flora types. We excluded studies using methodologies inconsistent with this definition (for example, field experiments sowing or planting at densities far higher than found in natural or semi-natural habitats), unless otherwise stated. For flower density values of common British plants from the AgriLand database (Baude et al. 2015), we used the number of flowers per $m^2$ of vegetative cover rather than per quadrat, to keep them comparable with studies reporting full-coverage, uniform-distribution densities. Where the unit of the source value (e.g. florets) differed from the floral unit used for production (e.g. capitulum), we converted abundance to the production unit with the same conversion factor for both, so that production and abundance always refer to the same floral unit.

For species with missing abundance data (mostly high-importance trees), we repeated the targeted literature search described above and reviewed the resulting values for reliability, replacing questionable values with a more reliable source where possible. For trees and shrubs, abundance was derived from per-tree counts of floral units and crown projection area where these were available (see below).

Each abundance value in Supplementary Data S1 carries a source label: "from database" (as above), "corrected_literature", "corrected_expert" (including unpublished data: J. Jachuła, unpublished data; M. Wrzesień, unpublished data), "corrected_literature&expert", "recalculated_crown" (derived from per-tree counts and crown projection area, see below) and "recalculated_basis" (re-expressed on the basis used by the tool with a stated conversion factor).

#### Flowering abundance of trees and shrubs

The Floral Resource Calculator tool requires flowering abundance as the number of floral units per $m^2$ of ground fully occupied by the species (full cover, uniform distribution). The tool then scales this value by the species' percentage cover in a habitat. Studies of trees and shrubs seldom report abundance in this form. They usually give the number of flowers or inflorescences per tree or per plant, and only sometimes the density of trees. We therefore converted such data to the tool basis for 23 species of trees and shrubs, as described below: 17 from per-tree counts and the crown projection area, and 6 from other bases. Per-tree counts are also available for ten further species, but for these the abundance used is the value reported in the compiled records or the literature, and the counts are given for information only (columns "Number of flowers per tree" and "Number of inflorescence per tree" in Supplementary Data S1).

##### *Conversion from crown projection area (17 species)*

For each species we divided the mean number of floral units per tree, $N$, by the area of the crown projection of one tree, $A$:

$$D = \frac{N}{A}, \quad A = \pi \left(\frac{d}{2}\right)^2$$

where $D$ is the abundance (floral units/$m^2$) and $d$ is the equivalent diameter of the crown projection area (m). This is the abundance in a closed stand of the species in which each tree occupies its own crown projection area and the crowns do not overlap. It matches the definition of abundance used in the tool and avoids a dependence on stand density, which differs among stands and is already represented by the cover in the habitat composition. $N$ is the number of flowers for species whose floral unit is a flower, and the number of inflorescences (for example catkins) for species whose floral unit is an inflorescence. Table S2.1 gives the floral unit used for each species.

The crown projection area was taken from the same study as the counts where it was reported (*Acer negundo*, *Betula pendula*, *Populus nigra*, *Quercus ilex*, *Q. rotundifolia* and *Q. suber*), from a separate study (*Alnus glutinosa*, *Pinus sylvestris*), or from the expert (*Quercus robur*, 59 $m^2$, confirmed with an independent check based on trunk circumference). Where no crown measurement was available, we assumed a typical crown width for the age and growing conditions of the counted trees (*Lonicera xylosteum*, *Prunus padus*, *P. serotina*, *Tilia cordata*), or calculated it from the planting spacing of the counted trees (*Robinia pseudoacacia*). These cases are marked "assumed" in Table S2.1. For species with no own counts, we used the values of a closely related species: *Betula pubescens* (values of *B. pendula*), *Quercus petraea* and *Q. pubescens* (values of *Q. robur*, accepted by the expert) and *Q. rotundifolia* (values of *Q. ilex*, treated as the same taxon).

##### *Other conversions (6 species)*

Where the source gave abundance on a different basis, we converted it to floral units per $m^2$ of crown projection or of plant cover by a factor given in Table S2.2: planting density (*Cotoneaster melanocarpus*); area of the crown surface (*Berberis vulgaris*, *Potentilla fruticosa*, *Quercus coccifera*); volume of the crown (*Fraxinus excelsior*); and ground area at less than full cover (*Rhododendron ferrugineum*). The value in the source, the conversion factor and its basis are given for each species in Supplementary Data S1 (columns "Density value in the source (before conversion)", "Conversion factor to the tool basis" and "Basis of the source value").

##### *Assumptions and limitations*

(i) Counts per tree are means over the trees, and in some studies over years, studied by the authors, and vary with tree age, size, light conditions and, for species such as oaks, between flowering years; abundance therefore refers to a typical flowering year of mature trees.

(ii) Crown projection areas of open-grown trees are larger than those of forest trees, so abundance may be underestimated for stands with narrow crowns and overestimated for open-grown trees.

(iii) The assumed or derived crown widths (five species) and the conversion factors for crown surface and crown volume (four species) are approximations; Supplementary Data S1 gives their ranges where known, and we consider them provisional until measured values are available.

(iv) Counts for several species come from few trees, often open-grown or park trees at a single site (for example *Acer negundo*, *Prunus padus*, *Tilia cordata*), and abundance is applied at full crown cover. For insect-pollinated trees this probably overestimates floral resources per unit area.

(v) Multi-layered or overlapping crowns are not represented, so abundance in dense stands may be underestimated.

The resulting values for trees were used in the tool in the same way as the values for herbaceous species: abundance multiplied by the production per floral unit and by the cover of the species in the habitat (Equation 1 in the main manuscript).

*Table S2.1. Floral unit abundance of 17 tree and shrub species calculated as the number of floral units per tree divided by the crown projection area. Fl, flower; Inf, inflorescence. The basis of the crown projection area is: measured, from the cited study; literature, from another study of the species; expert, estimate confirmed by the expert; assumed, typical crown width for the age and growing conditions of the counted trees; spacing, calculated from the planting spacing of the counted trees. Species marked † use the values of a related species.*

| Species | Floral unit | Floral units per tree | Source of the count | Crown projection area ($m^2$) | Basis of the crown area | Abundance (floral units/$m^2$) |
| --- | --- | --- | --- | --- | --- | --- |
| *Acer negundo* | Fl | 423,500 | Tormo Molina et al. 1996 | 28.67 | measured (Tormo Molina et al. 1996) | 14,772 |
| *Alnus glutinosa* | Inf | 7,370 | Piotrowska 2008 | 34.21 | literature (Bartkowicz & Paluch 2023) | 215 |
| *Betula pendula* | Inf | 16,962 | Ranpal et al. 2022 | 19.48 | measured (Ranpal et al. 2022) | 871 |
| *Betula pubescens* † | Inf | 16,962 | Ranpal et al. 2022 (*B. pendula*) | 19.48 | measured (*B. pendula*) | 871 |
| *Lonicera xylosteum* | Fl | 70,033 | Jabłoński & Kołtowski 2000 | 7.07 | assumed (crown width 3 m) | 9,907 |
| *Pinus sylvestris* | Inf | 3,963 | M. Wrzesień, unpublished data | 10.75 | literature (Sharma et al. 2017; Burczyk & Chalupka 1997) | 369 |
| *Populus nigra* | Inf | 7,600 | Tormo Molina et al. 1996 | 43.45 | measured (Tormo Molina et al. 1996) | 175 |
| *Prunus padus* | Fl | 609,433 | Jabłoński & Kołtowski 2000 | 28.27 | assumed (crown width 6 m) | 21,554 |
| *Prunus serotina* | Fl | 114,300 | Jabłoński & Kołtowski 2000 | 9.60 | assumed (crown width 3.5 m) | 11,906 |
| *Quercus ilex* | Fl | 718,160 | Gómez-Casero et al. 2004 | 32.17 | measured (Gómez-Casero et al. 2004) | 22,324 |
| *Quercus rotundifolia* † | Fl | 718,160 | Gómez-Casero et al. 2004 (*Q. ilex*) | 32.17 | measured (*Q. ilex*) | 22,324 |
| *Quercus suber* | Fl | 1,646,297 | Gómez-Casero et al. 2004 | 95.03 | measured (Gómez-Casero et al. 2004) | 17,323 |
| *Quercus robur* | Inf | 8,258 | J. Jachuła, unpublished data | 59.0 | expert | 140 |
| *Quercus petraea* † | Inf | 8,258 | J. Jachuła, unpublished data (*Q. robur*) | 59.0 | expert (*Q. robur*) | 140 |
| *Quercus pubescens* † | Inf | 8,258 | J. Jachuła, unpublished data (*Q. robur*) | 59.0 | expert (*Q. robur*) | 140 |
| *Robinia pseudoacacia* | Fl | 56,086 | Jabłoński & Kołtowski 1993 | 17.86 | spacing | 3,140 |
| *Tilia cordata* | Fl | 753,000 | Jabłoński & Kołtowski 1999b | 38.48 | assumed (crown width 7 m) | 19,566 |

*Table S2.2. Floral unit abundance of six shrub and tree species converted from other bases to floral units per $m^2$ of crown projection or of plant cover. Fl, flower; Inf, inflorescence.*

| Species | Floral unit | Value in the source | Conversion | Abundance (floral units/$m^2$) | Reference |
| --- | --- | --- | --- | --- | --- |
| *Cotoneaster melanocarpus* | Fl | 17,433 flowers per plant | × 2,000 plants per ha (5 $m^2$ per plant), planted ground | 3,487 | Jabłoński & Kołtowski 1996 |
| *Berberis vulgaris* | Fl | 1,500 per $m^2$ of crown surface | × 2.5 to crown projection (range 2–3: 3,000–4,500) | 3,750 | Szklanowska 1978 |
| *Potentilla fruticosa* | Fl | 314.4 per $m^2$ of crown surface | × 2 to crown projection (range 2–3: 629–943) | 629 | Denisow et al. 2013 |
| *Quercus coccifera* | Fl | 5,788 per $m^2$ of crown surface (mean of 4,719 and 6,857 in two years) | × 4 (crown as a sphere: surface $4\pi r^2$, projection $\pi r^2$); assumes crowns touching at 100% cover | 23,152 | Gómez-Casero et al. 2004 |
| *Fraxinus excelsior* | Inf | 50 per $m^3$ of crown (mean) | × 4.2 m, assumed crown depth (ellipsoid crown); provisional | 210 | Tormo Molina et al. 1996; Eisen et al. 2024 |
| *Rhododendron ferrugineum* | Fl | 2,178 per $m^2$ of ground (mean of 3,171 and 1,184) | ÷ 0.95 heath cover, to express per $m^2$ at 100% cover | 2,293 | Escaravage et al. 1997 |

All production and abundance values were reviewed by a domain expert (J. Jachuła). Every correction relative to the compiled records is documented in Supplementary Data S1: the supplementary sheets give, for each corrected value, the reference or source and a comment explaining the change (e.g. the calculation for recalculated values), and the references are listed in the reference sheet.

#### S2.3 Species names and data files

Species names follow the species lookup table of the tool. Synonyms are given in the form "A = B" (e.g. "Epilobium angustifolium = Chamaenerion angustifolium"); both names resolve to one PlantNo in the tool, and each such taxon has a single row. The curated dataset has 417 entries representing 415 species: *Cerastium* (PlantNo 888) and *Salix cinerea* (PlantNo 959) each have a second entry for an infraspecific taxon that shares the PlantNo of the species. The tool maps names to PlantNo through *species_lookup.csv* (1,237 name rows, 1,116 PlantNo values).

Supplementary Data S1 holds the full underlying data: all source records, minimum, maximum, and mean values, source labels, explanatory comments on each correction, and references. For modelling, only the subset required by the Floral Resource Calculator (FRC) tool was extracted: plant name, PlantNo, and each species' mean pollen, nectar, and sugar production and mean flowering abundance. These were compiled into two tool-ready files, *production_per_floral_unit.csv* and *floral_unit_density.csv*, which the tool reads directly. The remaining information in Supplementary Data S1 is retained for transparency and reference but is not used by the tool.

### S3. Modelling of flowering phenology

We describe the pan-European flowering-phenology observation database and the growing degree-day (GDD) modelling pipeline we used to derive species-specific flowering onset and duration models for the FRC tool. We also describe the reliability classification we applied to these model outputs and how we formatted the outputs into FRC input files.

#### S3.1 Flowering phenology observation database

We integrated flowering-phenology observations from five sources into a single database, harmonised to a common species-identifier scheme and row schema (species identity, coordinates, year, day-of-year, BBCH phenological stage, source). The combined dataset comprises 6,989,569 observation rows for 977 distinct species, spanning 1868–2026. Per-source species counts do not sum to 977, because most species are recorded by multiple sources (Table S3.1). We also reviewed a sixth candidate source, Walczyńska et al. (2025), but it yielded no entries suitable for extraction.

We tracked species identity via a single lookup table (*species_lookup.csv*), which maps name variants and subspecies-level entries to one integer SPECIES_ID per taxon: 1,106 name rows resolve to 987 distinct SPECIES_ID values, 977 of which have flowering observations. We matched every source against this table case-insensitively before adding any new entry, so that name or case variants reused an existing ID rather than creating a duplicate. Harmonisation corrected four recurring name-variant issues: case and grammatical-gender inconsistencies in the Latin binomial (e.g. *Euonymus verrucosa/verrucosus*), inconsistent hybrid notation (×), inconsistent aggregate/indeterminate formatting (e.g. "sp." vs. "agg."), and inconsistent genus-name capitalisation, all of which we normalised throughout.

Of the 977 distinct SPECIES_ID entries with flowering observations, 58 did not represent a single identified species: 46 genus-only identifications, 7 indeterminate ("sp.") entries, and 5 recognised species aggregates (e.g. *Rosa canina* agg.). We generated a restricted database by excluding the 53 genus-only and indeterminate entries, which do not correspond to a single species and are therefore unsuitable for species-specific modelling. We retained the 5 aggregates. This yielded 924 species and 6,813,164 rows. We used this restricted database as the input to the GDD modelling pipeline described below.

*Table S3.1. Summary of input data feeding the flowering phenology observation database.*

| Source | Description | Rows (onset, BBCH 60) | Species (onset) | Rows (peak, BBCH 65) | Species (peak) | Rows (end, BBCH 69) | Species (end) | Rows (total) | Species (total) | Timespan | Geographic scope | Latitude | Longitude | Sites |
|---|---|---|---|---|---|---|---|---|---|---|---|---|---|---|
| PEP725 | Pan European Phenology Project; the primary source. | 4,873,366 | 196 | 859,108 | 293 | 451,254 | 123 | 6,183,728 | 314 | 1868–2025 | Europe | 37.2–69.8°N | 10.2°W–31.0°E | 16,492 |
| DWD | Deutscher Wetterdienst wild-plant phenology network (34 species, 33 of them with onset records); only observations not already present in PEP725 are included, to avoid double-counting overlapping site-year observations. Records onset (and, for two species, peak flowering); this network does not track flowering end. | 728,610 | 33 | 19,223 | 2 | 0 | 0 | 747,833 | 34 | 1925–2026 | Germany | 47.4–55.0°N | 6.0–15.0°E | 6,462 |
| Ovaskainen et al. (2020) | Citizen-science phenology dataset, restricted to longitudes west of 44.67°E to keep the dataset within the pan-European geographic scope. | 39,413 | 363 | 0 | 0 | 13,403 | 224 | 52,816 | 363 | 1891–2017 | Eastern Europe, west of 44.67°E | 43.5–69.4°N | 21.2–44.7°E | 198 |
| Filipiak et al. (2022) and UJ | Nectar/pollen production database (Filipiak et al. 2022) also recording flowering start/end/peak dates, combined here with a source recorded as “UJ” in the original 2022 master flowering database — investigation traced | 1,808 | 543 | 605 | 322 | 1,687 | 526 | 4,100 | 560 | 1954–2016 | Europe | 37.0–68.2°N | 7.6°W–23.7°E | 62 |

| | | | | | | | | | | | | | | |
|---|---|---|---|---|---|---|---|---|---|---|---|---|---|---|
| | UJ's likely origin to this same source, though it could not be reconstructed from the raw Filipiak et al. (2022) file directly and was instead recovered from the master database itself. | | | | | | | | | | | | | |
| Jachuła et al. (2021, 2022) | Supplementary phenology dataset shared by J. Jachuła. | 364 | 91 | 364 | 91 | 364 | 91 | 1,092 | 91 | 2016–2019 | Poland | 51.0°N | 23.2°E | 1 |
| Total | | 5,643,561 | 900 | 879,300 | 569 | 466,708 | 750 | 6,989,569 | 977 | 1868–2026 | Europe | 37.0–69.8°N | 10.2°W–44.7°E | 17,146 |

#### S3.2 Growing degree-day modelling pipeline

We modelled flowering phenology in two separately fitted stages, onset and duration, using the Spring-Warming growing degree-day (GDD) approach, established for temperate flowering plants across broad geographic ranges (Hunter & Lechowicz 1992; Rauschkolb et al. 2025). We calculated daily mean temperature, $T_d$, from daily ERA5-Land gridded maximum and minimum temperature (Muñoz-Sabater et al. 2021), matching the climate data source used by the tool itself at prediction time. An earlier version of this pipeline used E-OBS (Cornes et al. 2018); we switched after finding a systematic offset between the two sources, with E-OBS giving about 5–10% more accumulated GDD than ERA5-Land across 85 test site-years, the difference increasing with base temperature. ERA5-Land also gave a lower cross-validated RMSE than E-OBS for 86% of the 472 species compared (median difference about 1 day); this comparison is indicative only, because the two runs also differed in the tested base-temperature range (−5 to 10 °C for E-OBS, −10 to 10 °C for ERA5-Land).

$$T_d = (T_{max,d} + T_{min,d})/2$$

(Equation 1)

We modelled onset with a single base temperature, $Tbase_{start}$, and no upper limit; each day's contribution followed the standard mean-temperature degree-day formulation (McMaster & Wilhelm 1997):

$$GDD_d = \max(0, T_d - Tbase_{start})$$

(Equation 2)

accumulated from 1 January (d = 1). We predicted flowering onset as the first day, $D_{onset,}$ on which cumulative GDD reached the species' fitted threshold, $GDD_{start,species}$:

$$GDD_{start}(D) = \sum_{d=1}^{D} GDD_d$$

$$D_{onset} = min\{D: GDD_{start}(D) \geq GDD_{start,species}\}$$

(Equation 3)

For duration, we used a separate base temperature, $Tbase_{duration}$, and, for species where fitting selected one, an upper heat-suppression threshold, $Tupper_{duration}$. For species without a fitted $Tupper_{duration}$, each day's contribution followed the same unbounded form as Equation 2, referenced to $Tbase_{duration}$. For species with a fitted $Tupper_{duration}$, we fully suppressed a day's contribution (setting it to zero, not capping it) once mean temperature exceeded the threshold; below $Tupper_{duration}$ the two forms are identical:

$$GDD_d = T_d - Tbase_{duration} \; if \; Tbase_{duration} < T_d \leq Tupper_{duration}, else \; 0$$

(Equation 4)

accumulated from the day of predicted onset ($D_{onset}$). We predicted flowering end as the first day, $D_{end}$, on which cumulative GDD reached the species' fitted duration threshold, $GDD_{duration,species}$:

$$GDD_{duration}(D) = \sum_{i=D_{onset}}^{D} GDD_i$$

$$D_{end} = min\{D: GDD_{duration}(D) \geq GDD_{duration,species}\}$$

(Equation 5)

For species with sufficient data (at least 5 usable observations), we selected $Tbase$ (both stages) and $Tupper_{duration}$ by leave-one-out cross-validation (Sections S3.2.1, S3.2.2); each stage’s GDD threshold ($GDD_{start}$, $GDD_{duration}$) is the mean accumulated GDD at the selected base across the species’ usable observations. Species with fewer observations use default base temperatures (Table S3.2, Table S3.3). We adopted full suppression above $Tupper_{duration}$, rather than capping a hot day’s contribution at $Tupper_{duration}$, because we selected and cross-validated the fitted $Tupper_{duration}$ values specifically against the suppression form; the two are not interchangeable.

##### S3.2.1 Modelling of flowering onset

We first categorised each species by the number of usable observations at the reference base temperature (Table S3.2).

*Table S3.2. Data-availability categories, species counts, and reliability treatment used in the flowering-onset GDD fitting pipeline.*

| Category | Criterion | Species | Treatment |
| --- | --- | --- | --- |
| excluded | Zero usable observations* | 12 | No prediction possible (RELIABILITY: no_data) |
| fallback_default | 1–4 usable observations | 363 | Default *Tbase* (5 °C) assumed; GDD threshold computed directly from available observations at that base (RELIABILITY: assumed_default) |
| low_confidence | 5–19 usable observations | 167 | Cross-validated fit (RELIABILITY: low_confidence or worse) |
| high_confidence | ≥20 usable observations | 311 | Cross-validated fit (RELIABILITY: reliable or worse) |

** Five of the twelve excluded species (Scilla siberica, Populus nigra, Astragalus lusitanicus, Pedicularis lapponica, Erophaca baetica) have usable observations at 0°C (the base temperature used for category assignment) but none at the 5°C fallback reference; see below.*

For low_/high_confidence species (n=478), we selected *Tbase* by leave-one-out cross-validation (LOOCV) across twenty-one candidate base temperatures (-10 to 10°C, 1°C steps), independently evaluating RMSE and MAE. Rather than selecting the base temperature with the absolute minimum error, we selected the warmest (least extreme) base temperature whose error was within 0.5 days of that minimum. We applied a parsimony rule similar in spirit to the one-standard-error rule used in cross-validation, but with a predefined, fixed tolerance of 0.5 days in place of one standard error. This addresses an artefact of pure minimisation that we observed: a colder base mechanically makes GDD accumulate faster (more days contribute, and each contributes more), a small but systematic effect that pure minimisation exploits in large samples. Species whose RMSE curve never reached a genuine minimum even when tested to −25 °C had a median n = 76 (some in the thousands), versus a median n = 7 for species with a genuine minimum; four of the 16 most extreme cases (*Avena sativa*, *Hordeum vulgare*, *Triticum aestivum*, *Helianthus annuus*) were annually re-sown crops (Section S3.2.6), whose flowering date reflects sowing date more than accumulated warmth. A second, independent safeguard requires that a candidate base’s “reached” count (observations whose cumulative GDD actually crossed the fitted threshold within the year) be at least 50% of the species’ full available sample and at least 5 observations, not merely a fixed absolute floor. Without it, a candidate can pass trivially by being self-consistent within an alreadydegenerate subset: for *Alnus glutinosa*, only 629 of ~113,000 available observations had a valid GDD value at a poorly suited candidate base, and all 629 satisfied a floor-only check. Under both rules together, the two criteria agreed on the exact base temperature for 208 of the 472 species with a valid fit (44.1%) and disagreed by ≥3 °C for 59; of these, the 45 otherwise labelled reliable or low_confidence are flagged unreliable_unstable_selection (Section S3.2.4). Exact agreement is limited partly because the tolerance band lets RMSE- and MAE-selection settle on adjacent, equally acceptable values; of the disagreeing species, most (146 of 264) differ by only 1 °C. Six species (Table S3.4) had no candidate base clear the 50% bar despite sufficient observations to attempt cross-validation; these fall back to the same default treatment as low-sample species (Table S3.2), with a distinct reliability label.

We extended the tested range in three steps, each triggered by a boundary diagnostic on the previous run: from an initial 0–10 °C to −5–10 °C (of the 124 species at the 0 °C boundary with complete curves, 40 still improved by at least 0.5 days down to −3 °C, 39 of them monotonically), then to −8–10 °C, and finally to −10–10 °C (of 40 assessable species at the −8 °C boundary, 38 stopped improving at −9 °C). A parallel check at the upper edge (10 °C) showed only weak evidence for extension (5 of 31 boundary species still improving), so we did not extend it. For species with a negative base temperature, days with mean temperatures below 0 °C contribute a median of 5% of the GDD accumulated to flowering onset (10% among reliable species), rising to 20–44% for early-spring species with very cold bases (e.g. *Galanthus nivalis*, *Tussilago farfara*, *Leucojum vernum*). Negative base temperatures have been reported for spring flowering: for example Shi et al. (2014), selecting the base temperature by RMSE minimisation as here, estimated −1.2 °C for *Prunus yedoensis*, within the −2 to 6 °C range previously reported for the species in Japan; we treat this as a statistical/ecological construct rather than a literal physiological threshold.

After the final extension, we ran a different, more fundamental check. Rather than asking whether some improvement was still available (diminishing returns), we asked whether the RMSE curve ever genuinely turns back up (a real interior minimum) or simply keeps decreasing toward whatever the tested boundary happens to be. Under pure minimisation, 61 species selected the −10 °C floor; we tested the 50 for which RMSE- and MAE-selection agreed out to −25 °C. Among the 37 with sufficient data, 21 (57%) showed a genuine interior minimum, spread across −10 to −22 °C rather than clustered, and 16 (43%) never turned around even at −25 °C. For these 16, the share of accumulated GDD coming from sub-zero days (at −25 °C) ranged from 0% (*Dittrichia viscosa*) to 56.7% (*Prunus cerasifera*): below 10% for 3 species, 10–20% for 6 (mostly crops) and above 20% for 7. A large share is consistent with exploitation of the mechanical bias described above rather than a real thermal threshold. Adopting the tolerance-based selection rule (above) moved most of these species off the boundary, although often only by 1–2 °C: of the 16, 14 no longer select −10 °C, and 8 of those select −9 or −8 °C. The number of species selecting the −10 °C floor fell from 61 to 5 (*Acer campestre*, *Carpinus betulus*, *Salix acutifolia*, *Echium creticum* and *Pastinaca sativa*, all labelled unreliable_poor_fit). *Crataegus monogyna*, one of the 16 species whose curve did not turn around, no longer selects the floor: no candidate base passes the sample-size safeguards for this species, and it is labelled unreliable_no_valid_fit.

We reclassified five species (*Scilla siberica*, *Populus nigra*, *Astragalus lusitanicus*, *Pedicularis lapponica*, *Erophaca baetica*) from fallback_default to excluded: category assignment and the fallback GDD threshold are computed at different reference base temperatures (0°C and 5°C respectively), and each of these species had no usable observations at the latter despite sufficient observations at the former, a data-availability edge case rather than a systematic issue.

##### S3.2.2 Flowering duration: *Tbase* / *Tupper* selection

We matched each flowering-end (BBCH 69) observation to its corresponding flowering-start (BBCH 60) observation for the same species, source, year and site (matched on rounded coordinates), retaining only unambiguous one-to-one matches with a positive duration (362,998 pairs). *Tbase*/*Tupper* selection for flowering duration then mirrors the onset approach (LOOCV, RMSE and MAE criteria, tolerance-based selection rather than pure minimisation): we evaluated 272 candidate models per species (sixteen base temperatures, 0–15 °C, each either without heat suppression or paired with one of sixteen upper heat-suppression thresholds, 20–35 °C), with GDD accumulated from the matched flowering-start day onward. Because this search has two dimensions, we applied the tolerance rule in two consecutive stages. First, as for onset, we selected the warmest base temperature for which at least one candidate lay within 0.5 days of the overall minimum RMSE. Second, at that base only, we selected the least restrictive model within 0.5 days of the best RMSE achievable at that base: the model without heat suppression if it qualified, otherwise the highest qualifying *Tupper*. Judging the second stage against the best RMSE at the chosen base, rather than the overall minimum, avoids selecting heat suppression where a model without it performs equally well at that base. Because the two stages are applied one after the other, the selected duration model can have a cross-validated RMSE at most 1 day higher than the best of the 272 candidates.

*Table S3.3. Data-availability categories, species counts, and treatment used in the flowering-duration GDD fitting pipeline (onset-to-end model).*

| Category | Criterion | Species | Treatment |
| --- | --- | --- | --- |
| excluded | Zero usable pairs | 1 | No prediction possible (RELIABILITY: no_data) |
| fallback_default | 1–4 usable pairs | 383 | Default $T_{base}$ = 10°C, unsuppressed, assumed |
| low_confidence | 5–19 usable pairs | 117 | Cross-validated fit |
| high_confidence | ≥20 usable pairs | 184 | Cross-validated fit |

Among the 299 species with both selections available, the two criteria agree on the exact (base, upper) combination for 116 (38.8%), and on whether heat suppression applies at all for 277 (92.6%). Unlike onset, the base dimension shows no sign of boundary truncation: *Tbase* = 0 °C is selected by only 11 of 299 species (3.7%) and *Tbase* = 15 °C by 17 (5.7%). Among the 101 species selecting heat suppression, 26 (25.7%) select the lower *Tupper* bound (20 °C). Extending the tested range down to 10 °C (base held fixed per species) found a genuine RMSE minimum within the tested range for all 26: for 16 (62%) the minimum lies exactly at 20 °C, so a lower *Tupper* does not improve the fit, while for the remaining 10 it lies at 12–19 °C, so their selected *Tupper* of 20 °C is a boundary value. This differs from onset’s base dimension: a lower *Tupper* is mechanically more restrictive, not less, so there is no equivalent shortcut for pure error minimisation to exploit, and clustering at the boundary is expected to reflect real signal rather than an artefact. No species selected the upper bound of the *Tupper* range (35 °C; the highest value selected was 30 °C).

##### S3.2.3 Outlier detection, fit quality, and bimodality

We applied three checks to every cross-validated species: (i) a fit-quality flag (good_fit/poor_fit) based on whether cross-validated $R^2$ was non-negative (both stages); (ii) GDD-outlier detection (onset only; 1.5 × interquartile-range rule on each species’ GDD-at-flowering values at a fixed reference base of 5 °C), re-fitting species with outliers excluded and adopting the refit where it lowered RMSE; and (iii) bimodality testing (onset only; species with $n \geq 20$, on the same GDD values after outlier screening), flagging a species only where a Gaussian-mixture-model BIC comparison and Hartigan’s dip test agree (BIC difference > 10 and dip-test $p < 0.05$; p-values bootstrapped for species with more than 72,000 observations). We flagged 193,315 observations as outliers across 306 species; a valid refit was obtained for 282 of them and adopted for the 275 where it lowered RMSE. We confirmed ten species as bimodal (*Convallaria majalis, Lilium martagon, Linnaea borealis, Malus sylvestris, Oenothera biennis, Polygonatum multiflorum, Sambucus racemosa, Solidago virgaurea, Stellaria graminea, Trifolium pratense*; n = 21–7,608, $p < 0.05$ on the dip test in every case). In none of the ten were the two mixture components dominated by different data sources (where “dominated” means more than 75% of a component’s observations come from one data source), so bimodality is not an artefact of combining sources; in seven, the components differed in mean latitude by more than 0.5 pooled standard deviations, consistent with geographically separate populations or ecotypes rather than a data-quality issue. This step assigns each species’ base RELIABILITY_LABEL (Section S3.2.4). For species where the outlier-excluded refit was adopted, the reported RMSE, MAE, $R^2$ and n refer to the retained observations only and are therefore optimistic.

##### S3.2.4 Consolidation and reliability labelling

We combined onset and duration results into a single per-species record. For onset, where the outlier-excluded refit (Section S3.2.3) was adopted, the final GDD threshold and the final *Tbase* always come from the same fit, either both from the refit or both from the original fit, because a threshold fitted at one base temperature is not meaningful when applied at another. Fit quality (good_fit/poor_fit, which determines the unreliable_poor_fit label) is likewise computed from the fit in use. We applied one additional downgrade to each stage’s RELIABILITY_LABEL: we relabelled a species unreliable_unstable_selection, overriding an otherwise reliable or low_confidence label, where the RMSE- and MAE-selection criteria disagreed substantially (onset: base temperatures differing by ≥3 °C; duration: disagreement on whether heat suppression applies at all) (Table S3.4).

We produced two deliverables: *Supplementary_GDD_modelling_results.xlsx* (seven sheets: README, Combined_summary, Onset_full, Duration_full, Methods_notes, Reliability_labels and Column_dictionary) and *FRC_phenology_input.csv* (tool-ready phenology parameters, $Tbase_{start}$, $GDD_{start}$, $Tbase_{duration}$, $Tupper_{duration}$, $GDD_{duration}$, plus RMSE/MAE and reliability for both stages, for the 276 species of the tool's species set, Section S3.2.6; the workbook covers all 853 modelled species, 840 of them after excluding 13 cultivated crop species from the tool input).

*Table S3.4. Final reliability label (FINAL_RELIABILITY) distribution for the onset and duration models, across all 853 modelled species.*

| FINAL_RELIABILITY | Onset (of 853) | Duration (of 685 species with a duration model) |
|---|---|---|
| reliable | 238 | 103 |
| low_confidence | 80 | 51 |
| assumed_default | 363 | 380 |
| unreliable_poor_fit | 99 | 138 |
| unreliable_bimodal | 10 | not tested |
| unreliable_unstable_selection | 45 | 7 |
| unreliable_no_valid_fit | 6 | 2 |
| no_data | 12 | 4 |
| no duration model | n/a | 168 |

##### S3.2.5 Reliability classification reference

We surface a FINAL_RELIABILITY label for each stage (onset, duration) on every species-level prediction in the tool. Species labelled no_data, unreliable_bimodal or unreliable_unstable_selection for either stage are not simulated; for all other labels we treat a low-confidence prediction as more useful than none, provided its reliability is visible, and users can restrict results with the phenology model quality filter (Table S3.5).

*Table S3.5. Definitions of the RELIABILITY_LABEL categories assigned to the onset and duration models.*

| Label | Meaning |
|---|---|
| reliable | A real per-species fit; good fit quality; RMSE- and MAE-selection agree (selection is by RMSE; MAE is a stability check). Fit quality is judged on the fit in use; the RMSE/MAE check on the first fit, before any outlier refit. |
| low_confidence | A real fit was attempted, with fewer observations/weaker support than the reliable tier. |
| assumed_default | No real fit was possible (too few observations); a default base temperature was assumed (5°C for onset; 10°C, unsuppressed, for duration) and the GDD threshold computed directly from the available observations at that base. |
| unreliable_poor_fit | A fit was attempted but predicts poorly (negative cross-validated $R^2$ of the fit in use). |
| unreliable_bimodal | The species' GDD-to-flowering distribution is confirmed bimodal; a single threshold does not describe this species' phenology. Onset only. |

| Label | Meaning |
| --- | --- |
| unreliable_unstable_selection | The RMSE- and MAE-based selection criteria disagree substantially about the fit itself (onset: base temperatures differ by 3°C or more; duration: they disagree on whether heat suppression applies); applies only to otherwise reliable or low_confidence species. Judged on the first fit, before any outlier refit. |
| unreliable_no_valid_fit | Enough observations existed to attempt cross-validation, but every candidate base temperature failed the minimum-sample-size safeguard, so no trustworthy fit could be found anywhere in the tested range. Distinct from no_data (no usable observations) and assumed_default (fewer than 5 usable observations, so cross-validation is never attempted). For onset it falls back to the default base (5°C) with a directly computed threshold; for duration no model is produced. |
| no_data | No usable observations exist for this species at all. |

##### S3.2.6 Restricting results to the floral resource tool's species set

The 853 species with a phenology model are a broader set than the species usable by the FRC tool, which additionally requires each species to have floral resource production (pollen, nectar, sugar) and floral unit abundance data; these data come from independent sources and do not fully overlap.

The tool’s species list is the curated set of 417 species selected for modelling (Section S1), for which production and abundance data were compiled where available. Restricting the 853-species phenology output to this list, matched by species ID, we obtained 276 species (66.2%) with both a resolved identity and usable phenology data, and wrote them to FRC_phenology_input.csv. Of the remaining 141 curated species, 139 have zero flowering-start observations anywhere in the database, a genuine data gap, mostly Mediterranean and Macaronesian shrubs and trees, as well as some grasses, outside the five sources’ geographic or taxonomic coverage. The other two are subspecies that share a species identity with another curated entry (*Cerastium fontanum* aggr. and subsp. vulgare; *Salix cinerea* subsp. cinerea and subsp. oleifolia), so each pair has a single phenology entry. We retained reliability labels for both stages and expose them to the tool’s end users alongside every prediction, rather than using them as a filtering criterion in this step. However, the tool itself does not simulate species labelled no_data, unreliable_bimodal or unreliable_unstable_selection for either stage (Section S3.2.5), nor species lacking abundance or production data, which leaves the 186 species reported in Section S6.

Thirteen cultivated crop species (*Avena sativa, Brassica napus, Brassica rapa, Fagopyrum esculentum, Helianthus annuus, Hordeum vulgare, Humulus lupulus, Linum usitatissimum, Pisum sativum, Secale cereale, Triticum aestivum, Vicia faba, Zea mays*) were modelled but are flagged excluded_from_tool_input in the workbook and left out of the tool input, because their flowering dates reflect sowing or management more than accumulated warmth; none of them belongs to the tool’s species set.

##### S3.2.7 Geographic extent and density of the calibration data

A prediction is only as reliable as the calibration data available at that location: we fitted the GDD models on flowering observations concentrated in central and western Europe, so predictions for locations distant from this coverage are extrapolations. To make this visible to the end user rather than implicit, the tool displays two geographic reference layers on its location-picker map: (1) a calibration bounding box, and (2) a continuous observation-density map (Figure S3.1). We derived both layers once, offline, from the restricted combined observation database (6,813,164 rows across 924 species, after excluding unresolved genus-only and species-indeterminate taxa; Section S3.1) and shipped them with the tool as static assets rather than recomputing them at run time.

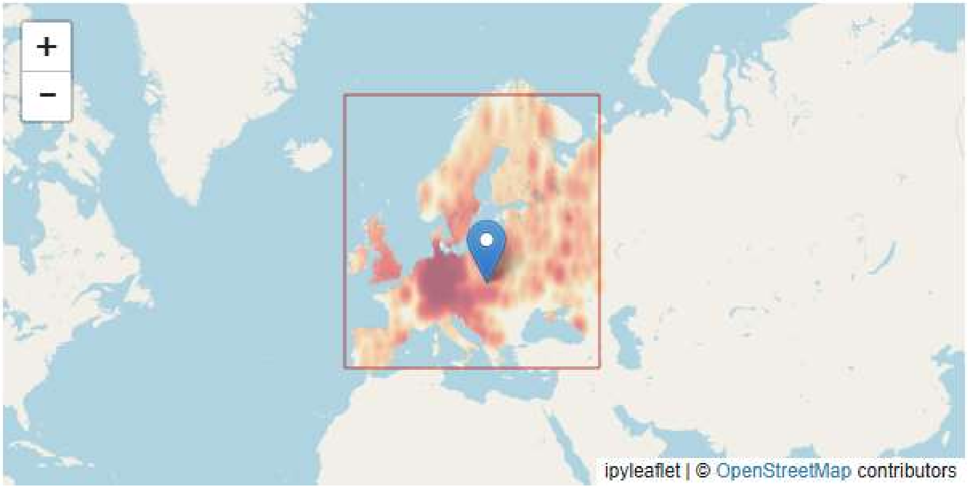

*Figure S3.1. Spatial extent and density of the flowering-observation data used to calibrate the GDD models as displayed in the Floral Resource Calculator (FRC) tool's map interface. The red box marks the extent of the flowering observations used for model calibration, outside of which predictions are extrapolations; shading shows the density of calibration observations (darker = more data, lighter = sparser and less reliable).*

The bounding box of these observations, after excluding three PEP725 records with erroneous coordinates (14.44°N, 48.35°E), is 37.03–69.75°N and 10.24°W–44.67°E. It rounds outward to the nearest whole degree (37–70°N, 11°W–45°E). We display it as a reference outline on the location-picker map, so query locations outside it fall outside the geographic range of every species’ calibration data.

Beyond this bounding box, we display a continuous density surface beneath the bounding-box outline as a shaded raster overlay, showing where calibration observations concentrate rather than merely their overall extent. We binned observations onto a $0.1° \times 0.1°$ longitude–latitude grid over a display extent of 34–72°N, 12°W–47°E (wider than the calibration bounding box described above, to avoid an abrupt visual cutoff at its edge) and smoothed them with a Gaussian kernel ($\sigma = 0.5°$). This is equivalent to a binned kernel density estimate and computationally tractable at the scale of the ~6.8-million-row restricted database, unlike a directly evaluated kernel density estimate. We then set grid cells whose centre falls over water to zero, using low-resolution Natural Earth land polygons, to prevent the smoothing step from visibly extending density across coastlines.

Because the map is rendered on a Web Mercator basemap, in which the spacing between parallels increases towards the poles, we resampled the grid so that row spacing is linear in Mercator y rather than in latitude; omitting this step displaces features away from the vertical centre of the display extent (a location at 51°N, for example, would otherwise render as if at approximately

55.6°N). We then log-transformed the density and contrast-stretched it between its 2nd and 98th percentiles across grid cells with non-zero smoothed density, rather than its full range, so that the very high density around the German DWD network (Section S3.1) does not compress the visible contrast elsewhere. We mapped the result to a sequential colour scale (pale = sparse, dark = dense), with per-cell opacity increasing with the same normalised density up to a maximum of 55%, so the basemap remains visible, and fully transparent where the smoothed density is zero.

#### S4. Tool functionality: outputs and analysis levels

The FRC tool generates outputs at three nested analysis levels, plant species, habitat, and landscape, matching the levels described in the main manuscript. Figure S4.1 gives an overview of the tool: the set-up steps, the options and example plots at each level, the phenology model quality filter and the results. At each level, several plot types are available, letting users inspect resource production at different temporal, taxonomic, and spatial resolutions without leaving the tool. Figure S4.2 shows an example single-species output, the ‘Daily production’ plot type at the species (plant) analysis level; Table S4.1 summarises every plot type available in the tool, the aggregation levels at which each can be displayed, and the analysis level(s) at which each becomes available.

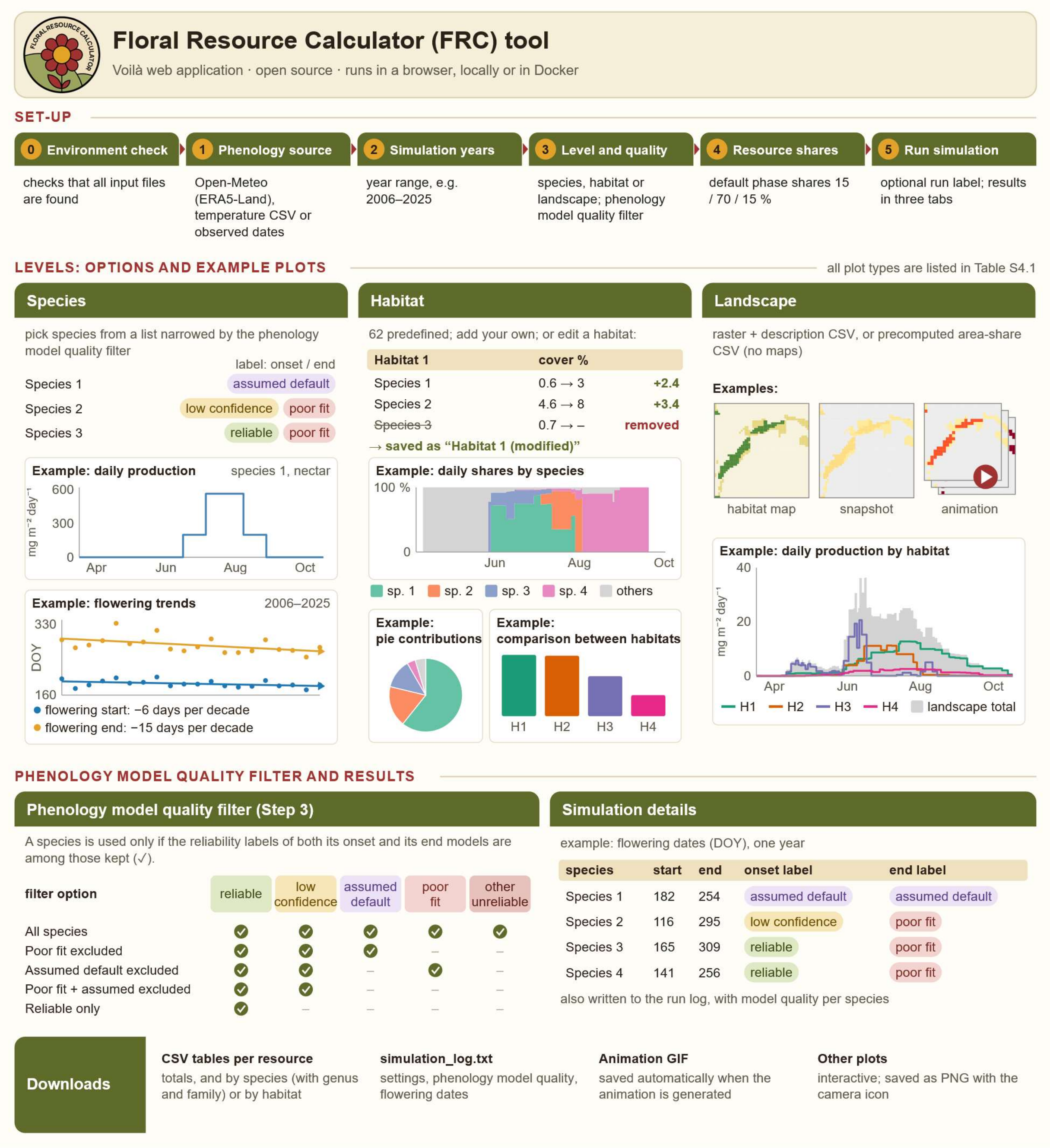

*Figure S4.1. Overview of the Floral Resource Calculator (FRC) tool, a Voilà web application implementing the workflow in Figure 1. Top: the six set-up steps. Middle: options and example plots at the species, habitat and landscape levels (all plot types are listed in Table S4.1). Bottom: the phenology model quality filter, the Simulation details tab and the files available for download. Example plots show nectar from the FRC example runs.*

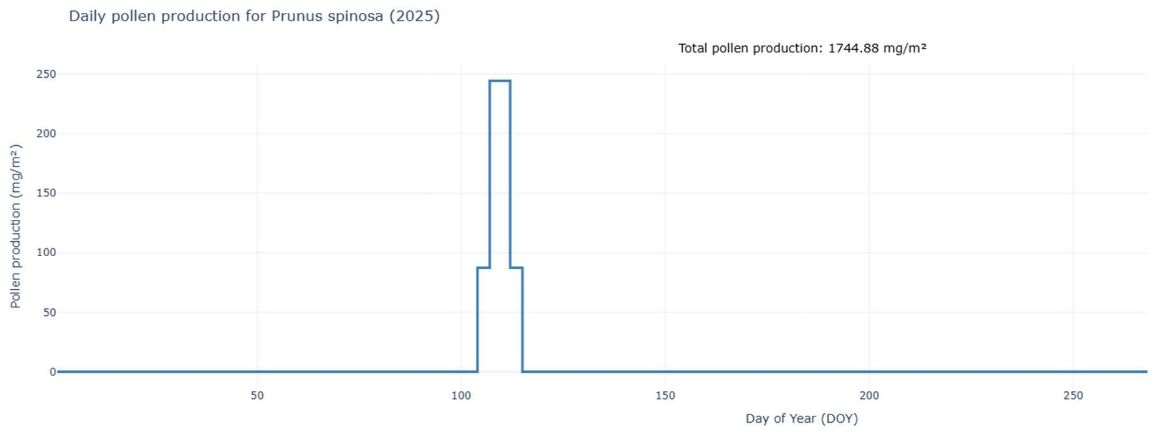

*Figure S4.2. Daily pollen production for an exemplary plant species, Prunus spinosa, using ERA5-Land weather data (fetched via Open-Meteo) for 2025 (latitude 50.0647, longitude 19.9450, Kraków). P. spinosa began flowering on April 14th (day 104) and ended on April 25th (day 115). Yearly pollen yield reached 1744.88 $mg/m^2$.*

*Table S4.1. Summary of the graphical outputs possible to be generated in the Floral Resource Modelling framework, depending on the analysis level selected by the user.*

| Plot type | Plot (aggregation) level | Plot type description | Species | Habitat | Landscape |
|---|---|---|---|---|---|
| **Daily production** | Species (plant) | Seasonal distribution of daily pollen production, illustrating day-to-day variation in resource availability throughout the year. At the habitat and landscape levels, additional distribution curves can be displayed for lower aggregation levels, such as individual plant species, genera, or families, and for specific habitats within the landscape. | x | x | x |
| | Genus | | | x | x |
| | Family | | | x | x |
| | Habitat | | | x | x |
| | Landscape | | | | x |
| **Daily shares** | Species (plant) | Daily shares of floral resource production, showing the relative contribution of individual plant species to total daily production throughout the year. Depending on the analysis level, contributions can be aggregated to genera or families, or, at the landscape level, to individual habitats. | | x | x |
| | Genus | | | x | x |
| | Family | | | x | x |
| | Habitat | | | | x |
| **Pie contributions** | Species (plant) | Pie contributions of floral resource production, showing the relative share of individual plant species in total production over a selected period (defined by start and end day of year, DOY). Depending on the analysis level, contributions can be aggregated to genera or families, or, at the landscape level, to individual habitats. | | x | x |
| | Genus | | | x | x |
| | Family | | | x | x |
| | Habitat | | | | x |
| **Comparison between habitats / Production contributions** | | Comparison between habitats, shown as a bar plot of total floral resource production during a selected period (defined by start and end day of year, DOY) for the selected habitats. At the landscape level this plot is labelled ‘Production contributions’; bars represent all | | x | x |

| | | | | | |
|---|---|---|---|---|---|
| | | habitats present in the landscape raster, weighted by their respective area within the landscape. | | | |
| **Flowering start trend** | Species (plant) | Year-by-year shift in flowering start date (DOY) across simulated years, shown as a scatter plot with per-species OLS regression lines and statistics (slope in DOY/year, $R^2$, p-value). Requires a minimum of 5 simulated years. | x | | |
| **Flowering end trend** | Species (plant) | As above for flowering end date (DOY). | x | | |
| **Landscape animation** | | Interactive animated heatmap showing the spatial distribution of daily floral resource production across the landscape for each day of the selected season. Requires a landscape raster input; not available when a precomputed habitat areas CSV is provided instead. | | | x |
| **Landscape snapshot (single day)** | | Static interactive heatmap of floral resource production across the landscape for a single selected day, with hover text giving the habitat and production value under the cursor. Same raster requirement as the landscape animation above. | | | x |

### S5. Example applications of the framework

To demonstrate the FRC's capabilities at both the habitat and landscape scale, we present two worked examples. Example 1 (habitat-level) illustrates successional change within a single habitat: land abandonment and biological invasion. Example 2 (landscape-level) illustrates landscape-scale management scenarios: intensification, diversification, and the agri-environment policy context.

#### S5.1 Common simulation settings

Both examples used daily temperature data fetched automatically from Open-Meteo's ERA5-Land reanalysis (grid cell nearest 52°N, 16.5°E), corresponding to the Wielkopolska region of central Poland, for the 20-year period 2006–2025. Temperature data were retrieved on 17 December 2026; because the reanalysis data served by Open-Meteo may be revised, re-running the examples with newly fetched data can shift predicted flowering dates by a few days. All plant species present in the tool's phenology database with a mapped presence in the relevant habitat(s) were included, with no additional species-level quality filtering applied beyond the tool's standard exclusion of species labelled no_data, unreliable_bimodal or unreliable_unstable_selection.

Daily resource production within each species' predicted flowering window follows the flowering-phase factor $f$ in Equation 1 of the main manuscript, which allocates production across three sub-phases − Beginning, Peak, and End − rather than assuming a uniform daily rate, and applies identically to pollen, nectar, and sugar production. Two settings control this independently: the percentage share of total production assigned to each phase, and the fraction of the flowering window each phase spans. Both worked examples used the tool's defaults for each: a 15% / 70% / 15% share of total resource output across the Beginning, Peak, and End phases, respectively, and a single global 0.275 / 0.725 split defining where those phases fall within the flowering window, meaning Peak is assumed to run from 27.5% to 72.5% of the way through flowering for every species without its own override.

#### S5.2 Example 1: Successional change within a habitat: land abandonment and biological invasion

Floral resource production was simulated for the four fallow age-class habitats defined in the tool's habitat classification: FALLOWS1_2YRS_PL (1–2 years since abandonment), FALLOWS3_5YRS_PL (3–5 years), FALLOWS6_10YRS_PL (6–10 years), and FALLOWS11_15YRS_PL (11–15 years), under the common settings above (Section S5.1). Each habitat was simulated independently of any landscape context, allowing direct comparison of floral resource quantity, seasonal timing, and species composition across the successional chronosequence (Table S5.1).

*Table S5.1. Peak daily production and dominant species contribution by fallow age and resource type (representative year 2015, matching Figure 2 of the main manuscript). N species = number of species contributing >0% of that stage/resource’s seasonal total.*

| Resource | Fallow age | Peak day (DOY) | Peak value ($mg/m^2/day$) | N species | Top 3 contributors (% of seasonal total) |
| --- | --- | --- | --- | --- | --- |
| Pollen | 1-2 years | 211 | 14.9 | 10 | *Raphanus raphanistrum* (44.0%); *Stachys palustris* (15.3%); *Lamium album* (9.2%) |
| Pollen | 3-5 years | 205 | 35.4 | 13 | *Daucus carota* (20.4%); *Hypericum perforatum* (16.4%); *Solidago canadensis* (14.3%) |
| Pollen | 6-10 years | 223 | 38.0 | 5 | *Solidago canadensis* (66.0%); *Solidago gigantea* (10.7%); *Tanacetum vulgare* (10.2%) |
| Pollen | 11-15 years | 205 | 54.8 | 9 | *Solidago canadensis* (26.6%); *Artemisia vulgaris* (25.9%); *Hypericum perforatum* (16.7%) |
| Nectar | 1-2 years | 211 | 182.8 | 10 | *Stachys palustris* (33.5%); *Lamium album* (23.1%); *Achillea millefolium* (19.6%) |
| Nectar | 3-5 years | 223 | 222.1 | 11 | *Daucus carota* (25.8%); *Achillea millefolium* (21.9%); *Lamium album* (15.2%) |
| Nectar | 6-10 years | 223 | 228.4 | 3 | *Solidago canadensis* (69.9%); *Solidago gigantea* (26.5%); *Cirsium arvense* (3.6%) |
| Nectar | 11-15 years | 223 | 95.2 | 6 | *Solidago canadensis* (45.5%); *Achillea millefolium* (39.1%); *Cirsium arvense* (10.8%) |
| Sugar | 1-2 years | 211 | 88.1 | 10 | *Stachys palustris* (41.9%); *Lamium album* (20.3%); *Achillea millefolium* (17.2%) |
| Sugar | 3-5 years | 223 | 111.9 | 11 | *Daucus carota* (28.3%); *Achillea millefolium* (18.7%); *Solidago canadensis* (17.3%) |

| | | | | | |
|---|---|---|---|---|---|
| Sugar | 6-10 years | 223 | 134.7 | 3 | *Solidago canadensis* (75.0%); *Solidago gigantea* (22.0%); *Cirsium arvense* (3.0%) |
| Sugar | 11-15 years | 223 | 51.5 | 6 | *Solidago canadensis* (55.6%); *Achillea millefolium* (31.6%); *Cirsium arvense* (10.2%) |

#### S5.3 Example 2: Landscape-scale management scenarios: intensification, diversification, and the agri-environment policy context

We applied the framework to an example 1 × 1 km agricultural landscape located in the Wielkopolska region of central Poland, rasterised at 1 m resolution (1000 × 1000 pixels) and generated based on the Database of Topographic Objects (BDOT10k), which provided land-cover information (Table S5.2). Individual arable field boundaries were manually vectorized to allow arable field parcels to be identified and manipulated independently in the management scenarios described below.

Five landscape configurations were evaluated (resulting habitat area coverage summarized in Table S5.3):

*Scenario 0: Baseline*. Current situation.

*Scenario 1: 10% arable → fallows*. A subset of arable field parcels was reclassified as early-successional fallow (1–2 years post-abandonment). Parcels were selected so that their combined area matched 10% of total arable land area as closely as possible.

*Scenario 2: Adding 2m field margins*. A 2 m-wide margin strip was added along field boundaries, comprising both true field-to-field boundaries and boundaries between arable land and any adjacent non-arable habitat.

*Scenario 3: Fallow + margins (scenario 1 + scenario 2)*. The combination of scenario 1 and scenario 2 applied to the same baseline landscape; where a margin pixel fell within a parcel already converted to fallow under scenario 1, the fallow classification took precedence.

*Scenario 4: Meadows → pastures*. All areas classified as Continental seasonally wet and wet grasslands (CON_E3) were reclassified as intensively managed pasture, i.e. reassigned to a land-cover class with no floral resource contribution.

*Table S5.2. Land-cover classification used in the example landscape.*

| Raster value | Land-cover class | Habitat code | Floral resource habitat |
|---|---|---|---|
| 1 | Arable Land | — | no floral resources |
| 5 | Building | — | no floral resources |
| 8 | Urban | — | no floral resources |
| 9 | Urban | — | no floral resources |

| | | | |
|---|---|---|---|
| 13 | Roadside Verge | RVMEDIUM_PL | Road verges along roads with medium traffic volume (ca. 150 vehicles/hour) |
| 33 | Fallows abandoned for 1–2 years | FALLOWS1_2YRS_PL | Fallows abandoned for 1–2 years |
| 35 | Pasture | — | no floral resources |
| 41 | Copse | WOODLOTS_PL | Woodlots |
| 60 | Mixed Forest | CON_G4 | Continental mixed deciduous and coniferous woodland |
| 90 | Freshwater | — | no floral resources |
| 110 | Natural Wet and Seasonally Wet Grassland | CON_E3 | Continental seasonally wet and wet grasslands |
| 122 | Small Road | — | no floral resources |
| 123 | Track | — | no floral resources |
| 160 | Field Boundary | FM6_10HA_PL | Field margins along fields of 6–10 ha |
| 207 | Stream | — | no floral resources |
| 213 | Individual Tree | — | no floral resources |

*Table S5.3. Percentage of total landscape area (1 $km^2$, 1,000,000 pixels) occupied by each floral resource habitat, per scenario.*

| Habitat code | Floral resource habitat | Scenario 0 | Scenario 1 | Scenario 2 | Scenario 3 | Scenario 4 |
|---|---|---|---|---|---|---|
| CON_E3 | Continental seasonally wet and wet grasslands | 6.86 | 6.86 | 6.86 | 6.86 | 0.00 |
| CON_G4 | Continental mixed deciduous and coniferous woodland | 6.38 | 6.38 | 6.38 | 6.38 | 6.38 |
| FALLOWS1_2YRS_PL | Fallows abandoned for 1–2 years | 0.00 | 6.93 | 0.00 | 6.93 | 0.00 |
| FM6_10HA_PL | Field margins along fields of 6–10 ha | 0.04 | 0.04 | 3.37 | 2.85 | 0.04 |
| RVMEDIUM_PL | Road verges (medium traffic) | 0.80 | 0.80 | 0.80 | 0.80 | 0.80 |
| WOODLOTS_PL | Woodlots | 0.05 | 0.05 | 0.05 | 0.05 | 0.05 |

Results for landscape-level pollen resources simulation are presented in the main manuscript (Figure 3). The nectar results (Figure S5.1) follow the same qualitative pattern as pollen but with substantially larger swings. Converting 10% of arable land into fallows (scenario 1) nearly doubles seasonal nectar output (+99%, vs. +50% for pollen), while adding field margins (scenario 2) contributes a much smaller gain (+26%, vs. +46% for pollen): fallow outperforms margins for both resources, though the gap between them is far wider for nectar. Pasture intensification (scenario 4) removes 51% of seasonal nectar output, considerably more than its 21% pollen loss, indicating that wet grasslands are a disproportionately important nectar source relative to their pollen contribution.

Peak pollen production timing varies widely between years, driven by year-to-year weather acting on a fixed landscape (Figure S5.2): across all scenarios the peak falls between day 97 and day 135, and within a single scenario it shifts by up to 38 days (scenario 2). In contrast to nectar, this shift has little compositional consequence. The pollen peak is a short pulse of tree flowering in the woodland, mainly Fraxinus excelsior (the highest day in 16 of 20 baseline years), Alnus glutinosa or Betula pendula, so woodland supplies 95–100% of pollen at the peak in the baseline and 96–100% in scenario 4 in every year. In scenarios 1–3, fallow forbs and field margins add a small share in some years, but woodland's share at the peak never falls below 85%.

Nectar's peak timing spans a similar range to pollen's (day 148–183, span 35 days, versus 97–135, span 38 days, across all scenarios), but its habitat composition at the peak varies much more between years (Figure S5.3): in the baseline, woodland supplies 54–89% and wet grassland 8–39% of nectar at the peak, depending on the year. Under scenario 4, wet grassland contributes 0% at the nectar peak in all 20 modelled years, so the nectar loss in scenario 4 does not depend on year-to-year weather.

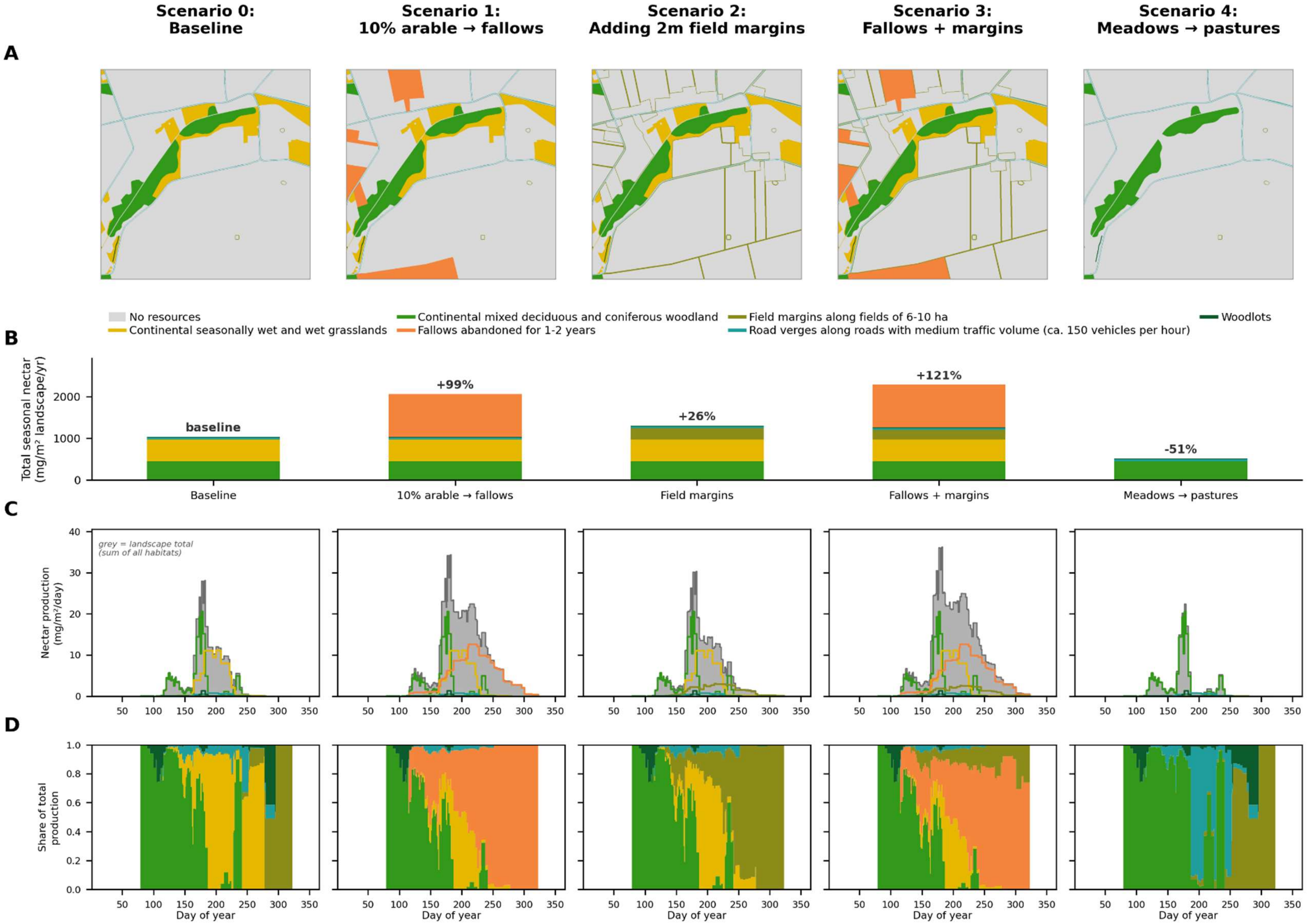

*Figure S5.1. Nectar production across five landscape-management scenarios in a 1 × 1 km agricultural landscape in central Poland, representative year 2015. (A) Landscape composition maps. (B) Total seasonal nectar production by habitat, with percentage change*

*relative to baseline (scenario 0) labeled above each bar. (C) Daily nectar production by habitat and landscape total (grey). (D) Relative habitat contribution to daily nectar production across the season. Scenarios: scenario 0 − baseline landscape; scenario 1 − 10% of arable land converted to early-successional fallow (1–2 years post-abandonment); scenario 2 − addition of 2 m field margins along arable field boundaries; scenario 3 − combined scenario 1 + scenario 2; scenario 4 − conversion of semi-natural wet grasslands (Continental seasonally wet and wet grasslands, CON_E3) to intensively managed pasture (no floral resources). Colors are consistent across panels A–D; grey in panel C denotes the landscape total (sum of all habitats), distinct from the light grey "no resources" land cover shown in panel A.*

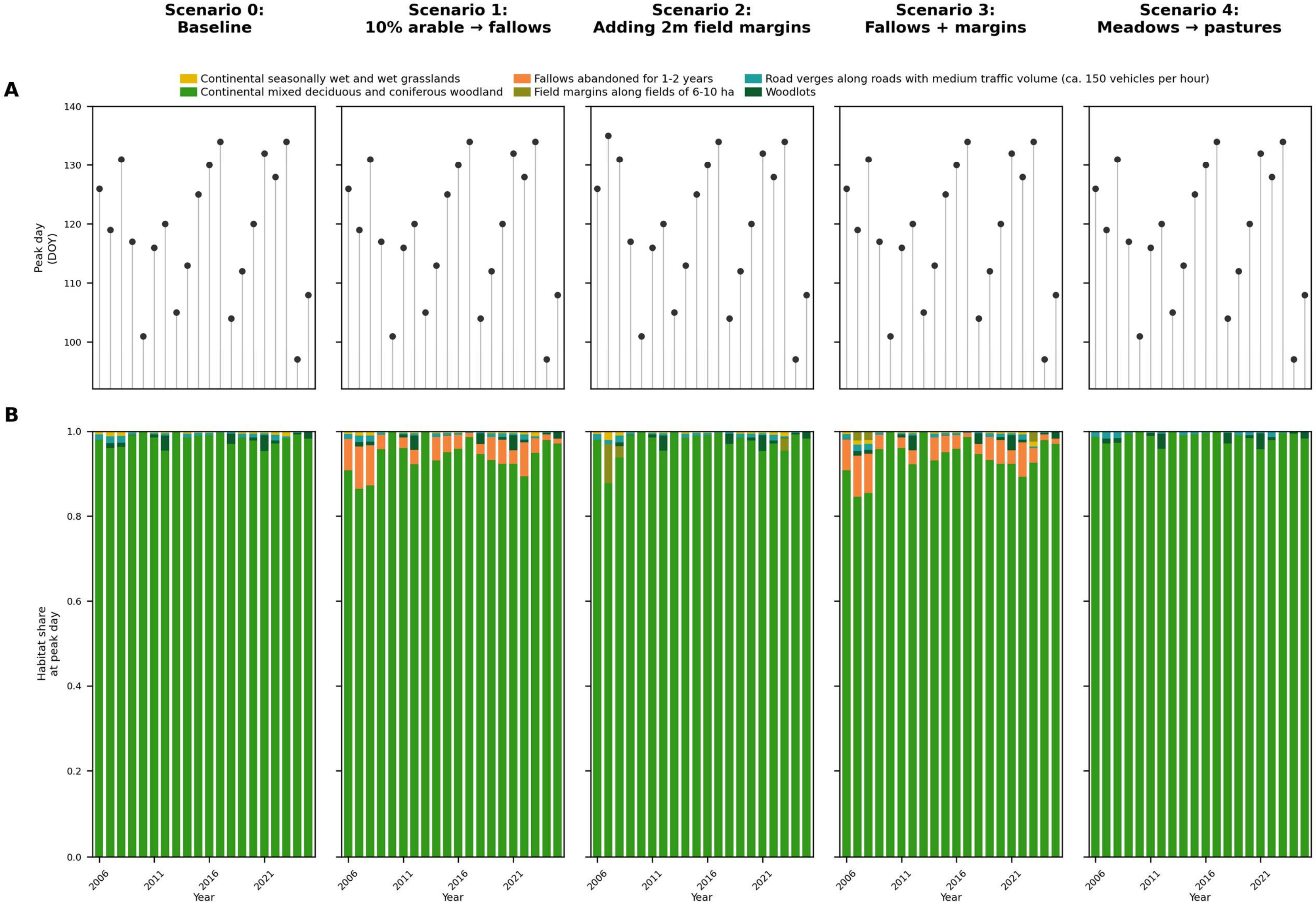

*Figure S5.2. Interannual variability in peak pollen production timing and habitat composition, across all 20 modelled years (2006–2025), for all five scenarios. (A) Day of year of peak production for each of the 20 modelled years. (B) Habitat composition at each*

*year's peak production day. Total seasonal pollen output is fixed by the model's mass-conservation design (see Methods in the main manuscript); only the timing and day-specific composition of peak production vary with year-to-year weather. Scenarios: scenario 0 − baseline landscape; scenario 1 − 10% of arable land converted to early-successional fallow (1–2 years post-abandonment); scenario 2 − addition of 2 m field margins along arable field boundaries; scenario 3 − combined scenario 1 + scenario 2; scenario 4 − conversion of semi-natural wet grasslands (Continental seasonally wet and wet grasslands, CON_E3) to intensively managed pasture (no floral resources).*

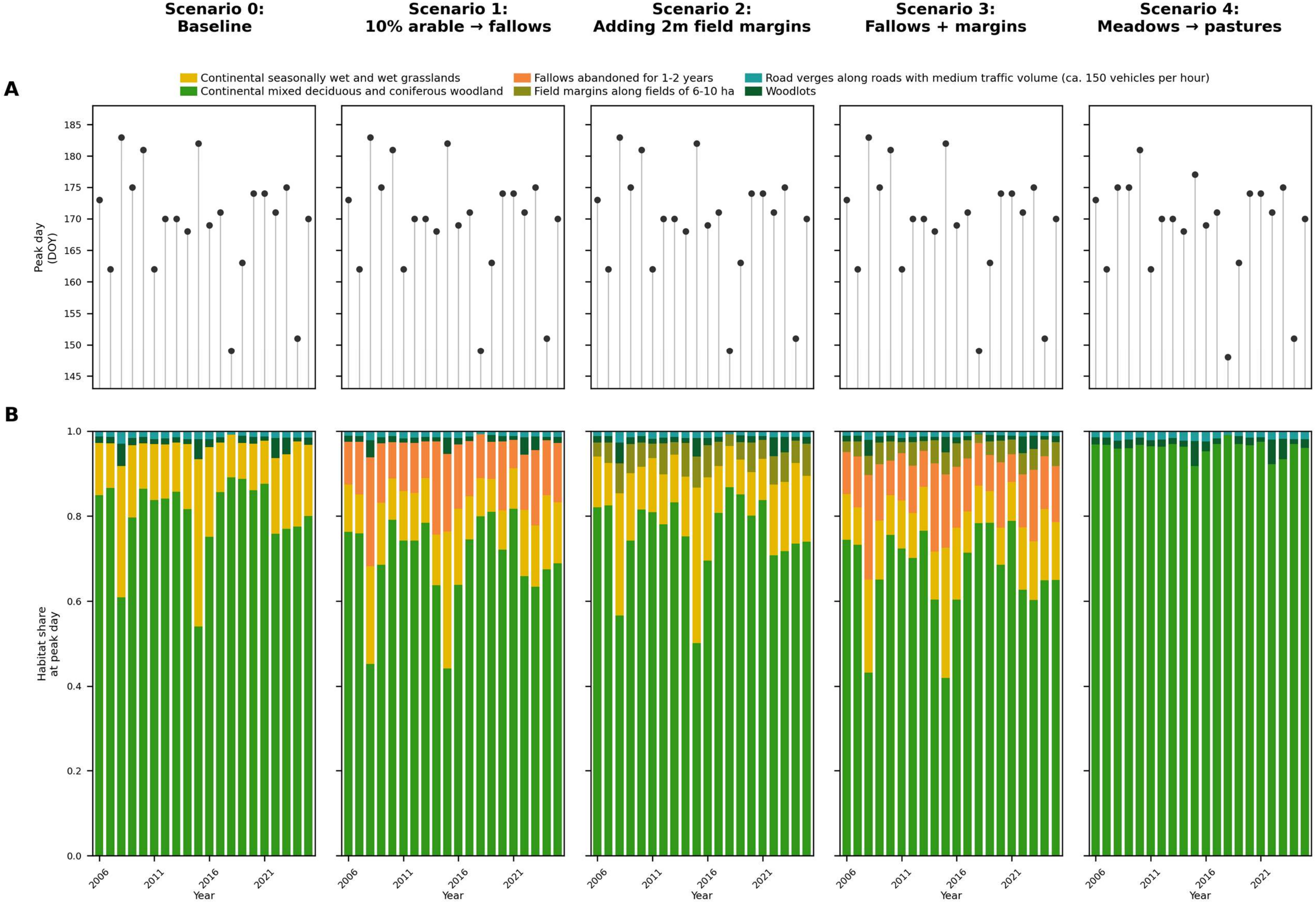

*Figure S5.3. Interannual variability in peak nectar production timing and habitat composition, across all 20 modelled years (2006–2025), for all five scenarios. (A) Day of year of peak production for each of the 20 modelled years. (B) Habitat composition at each*

*year's peak production day. Total seasonal nectar output is fixed by the model's mass-conservation design (see Methods in the main manuscript); only the timing and day-specific composition of peak production vary with year-to-year weather. Scenarios: scenario 0 − baseline landscape; scenario 1 − 10% of arable land converted to early-successional fallow (1–2 years post-abandonment); scenario 2 − addition of 2 m field margins along arable field boundaries; scenario 3 − combined scenario 1 + scenario 2; scenario 4 − conversion of semi-natural wet grasslands (Continental seasonally wet and wet grasslands, CON_E3) to intensively managed pasture (no floral resources).*

### S6. Restrictions on the use of the model

Several assumptions and known limitations should be considered when interpreting model outputs or applying the framework beyond its current scope.

*Production and abundance inputs*. Annual production per floral unit is held constant across a simulated season; only its temporal distribution responds to temperature via the phenology model. Production is known to also vary with precipitation, humidity, and pollinator visitation (see main manuscript, "Assumptions and simplifications"), so estimates should be read as representative of typical conditions rather than a specific year's actual production. For species whose production was recalculated from daily values multiplied by the flower lifespan (e.g. *Cirsium* spp.), the resulting production per floral unit is uncertain. This is a particular problem for long-lived flowers, where a daily measurement may capture only a snapshot of the flower's life: in many Asteraceae, nectar is secreted mainly in the female phase, after pollen release, and may be partly reabsorbed at the end of the flower's life. The share of production in each phase is not known.

Flowering abundance assumes full coverage and a uniform distribution of the species within its unit area; where source studies did not clearly report the cover conditions under which abundance was measured, this may lead to underestimation for non-uniform or patchy stands. For trees and shrubs, abundance rests on counts from few trees and is applied at full crown cover, so values for insect-pollinated species are probably overestimated (Section S2.2). Oak values are particularly uncertain: the *Quercus robur* count is a single unpublished value, and *Q. petraea* and *Q. pubescens* use it.

Of the 417 entries selected for modelling, 200 currently have floral unit abundance, production data for pollen (or for nectar and sugar together), and a usable phenology model, and can be simulated.

*Phenology model*. The Spring-Warming GDD approach assumes that flowering is driven by warmth accumulated above a base temperature. This fits most species well, but there are four limitations.

(1) Early-spring species. Some early-flowering species are fitted with very cold base temperatures. *Alnus glutinosa*, *Anemone nemorosa* and *Tussilago farfara* are labelled reliable, yet their bases are −4 to −9 °C, and 10–21% of their accumulated GDD comes from days below 0 °C (up to 44% in *Leucojum vernum*). Their flowering probably also depends on chilling or day length, which the model does not include. Predictions for such species should be treated with caution, even when labelled reliable.

(2) Short flowering windows. The three flowering phases are counted in whole days, so very short windows are represented coarsely. For *Betula pendula* (median flowering duration 9 days), a one-day change in predicted length can visibly change the shape of the daily production curve, although not the seasonal total.

(3) Values at the edge of the tested range. Some species select the lowest or highest value tested: for onset, −10 °C (5 species) and 10 °C (42 species); for duration, a base of 0 °C (11 species) or 15 °C (17 species), and an upper threshold of 20 °C (26 species, 10 of which would fit better with a lower value). For these species the true optimum may lie outside the tested range.

(4) Checks applied to onset only. Outlier screening and bimodality testing were applied to the onset model only. Duration labels therefore rest on fit quality and the RMSE/MAE stability check alone. The unreliable_unstable_selection label is judged on the first fit, before any outlier-excluded refit.

*What the phenology reliability label does and does not guarantee*. RELIABILITY_LABEL and RMSE/MAE are computed from cross-validation pooled across a species' full geographic calibration range (potentially spanning most of Europe). A species can show a good pooled fit while still being biased for a specific sub-region whose climate differs from what dominates its calibration sample; conversely, a location well within a species' typical range is more likely to be well represented. The reliability label is a property of the fit's aggregate cross-validated accuracy, not a guarantee of accuracy at any single location. Section S3.2.7's bounding box and observation-density map (Figure S3.1) provide the more direct signal for this: predictions for locations outside the calibration bounding box, or in areas of sparse observation density, are extrapolations and should be treated accordingly regardless of the associated species' reliability label. Note that this bounding box and density map are pooled across all 924 species in the calibration database, not species-specific. Thus an individual species' own observations may cover a substantially smaller extent than the pooled map suggests, so a location falling within the pooled bounding box or a dense pooled region does not guarantee comparably dense coverage for any particular modelled species.

*Scope and currency of the underlying data*. Species coverage (417 curated species, 62 pre-built habitats), the phenology observation database, and the geographic calibration extent (Section S3.2.7) reflect a snapshot of the "living databases" described in the main manuscript, and are expected to be periodically updated as new data become available (see “Data Availability Statement” in the main manuscript). Predictions outside Europe, or for species and habitats not currently represented, are outside the framework's tested scope.
